# Bacterial Cell Age and Antimicrobial Persistence

**DOI:** 10.64898/2026.12.24.776603

**Authors:** Ronan A. Murphy, Caroline Zanchi, Alexandro Rodríguez-Rojas, Jens Rolff

## Abstract

Antibiotic persistence allows genetically susceptible bacteria to survive antimicrobial treatments, yet the physiological origins of this phenotypic heterogeneity remain poorly understood. Here, we investigate how cellular aging and parental physiological history shape persistence in *Escherichia coli* using a Baby Bell Column to isolate synchronized populations of newly divided daughter cells. Persisters were rarely detectable in newborn daughters derived from exponentially growing populations but emerged as these populations developed. By contrast, newborn daughters derived from stationary phase populations consistently exhibited persistence, despite their comparable chronological age, suggesting that persistence-associated physiological states are transmitted across bacterial generations. Although supplementation with MOPS reduced persistence in parental populations, it did not prevent its emergence in daughter populations, indicating that additional mechanisms beyond protein aggregation contribute to this phenotype. Comparative transcriptomics revealed distinct signatures of respiratory metabolism associated with persistence, including differential expression of the NADH dehydrogenase I (*nuo*) operon. Consistent with a contribution of respiratory metabolism, Zn^2+^ supplementation reduced persistence in parental populations. Together, our findings identify cellular aging and parental physiological history as determinants of bacterial population heterogeneity and implicate respiratory metabolism in the emergence of antibiotic persistence. These results establish a conceptual link between asymmetric cell division, physiological inheritance and antimicrobial survival, providing a new framework for understanding the origins of bacterial persistence as well as a target for anti-persister treatments.

## Introduction

Aging is the deterioration of biological functions over time. In bacteria (*Caulobacter crescentus*) and yeast (*Saccharomyces cerevisiae*), daughter cells which inherit old biological structures from parent cells exhibit lower fitness and a progressive decline (Ackermann et al., 2007; Erjavec et al., 2008). This is also the case for *Escherichia coli*, where cell division is asymmetric and results in the preferential migration of old and defective cellular material to one pole of the cell: the cell ages (Proenca et al., 2024; Rang et al., 2011; Stewart et al., 2005; Winkler et al., 2010). This aging process changes cell phenotypes even in genetically homogenous populations which can have consequences for the formation of stress-resistant phenotypes.

Like age, persistence, a fraction of the population which can survive transient stresses including antimicrobial exposure, is a feature of phenotypic variance within an isogenic population (Balaban et al., 2019; Łapińska et al., 2019a; Leszczynska et al., 2013; Luidalepp et al., 2011). Phenotypic resistance against antimicrobials is increasingly recognised as a cause of treatment failures with the surviving cells able to resume growth and re-colonise in the event of dropping antibiotic concentrations (Huemer et al., 2020; La Rosa et al., 2022). And it has been shown that these surviving cells can serve as a reservoir for future resistance mutations and the selection of genetic resistance (Van Den Bergh et al., 2016). Recent work has shown a link between cell aging and the ability of *E. coli* to form antimicrobial persister sub-populations (Proenca et al., 2025).

A wide variety of mechanisms and processes have been implicated in the switch of a sub-population of bacterial cells to antimicrobial persister phenotypes (Niu et al 2024). Included are toxin/antitoxin systems (TA), stress and stringent responses (RpoS, ppGpp etc), inter-cell signaling, among others. Regardless of the specific underlying mechanism, cells of the persister sub-population are commonly slow- or non-dividing, a trait which allows them to evade antimicrobial killing (Balaban et al., 2004; Brauner et al., 2016; Niu et al., 2024). Many of the mechanisms that induce persistence – and in common with aging – appear to be conserved across bacterial species as bet-hedges against sudden population-level shocks (Kim and Wood, 2016).

Links have been made between protein aggregation and persister formation and the fact that protein aggregates are asymmetrically distributed to daughter cells during *E. coli* cell division, although, metabolic, physiological and gene expression heterogeneities associated with inheritance have also been described (Proenca et al., 2024; Şimşek and Kim, 2018). We therefore expect fewer persisters to be found among the new pole daughter cells which have received less of the damaged proteins during cellular segregation and division (Leszczynska et al., 2013; Luidalepp et al., 2011). Furthermore, evidence shows that the same segregation process becomes less efficient for a given cell over time – driving the aging process itself – meaning that the new pole daughter cells of older parents receive more protein aggregates than new pole daughters of younger cells (Łapińska et al., 2019b; Proenca et al., 2025). Therefore, we also expect newborn daughters of older cells to form more persisters than daughters of younger cells.

To date, studies of persistence have been carried out in age-heterogenous batch cultures or single cell microfluidic studies of old pole daughters (sometimes referred to as mother cells) but have neglected new pole daughter cells. To test our assumptions for new pole daughters, we employed the *E. coli* Baby Cell Column to isolate synchronised *E. coli* cultures comprising only newly divided new pole daughter cells, thereby controlling for both population age and heterogeneity (Bates et al., 2005). The Baby Cell Column traps old pole cells in place via their flagella, allowing for discrete collection of new pole daughter cells immediately after cell division in sufficient quantities to study the persister sub-population.

Given that genetically uniform bacterial cell populations are heterogenous with respect to persister formation we predicted that cell age and demography is a strong candidate to drive antimicrobial persister formation and hence explain this heterogeneity (Balaban et al., 2004). We further investigated, if the age of the mother cell influences the persister formation of daughter cells.

## Results

### Persistence is associated with bacterial cell age and parental physiological history

We used the Baby Cell Column to isolate homogenous populations of *E. coli* NK9386 new pole daughter cells from parent cells which were either in exponential or stationary phase (Figure 1A, S1). Persisters were enumerated using the established ciprofloxacin persister assay (Dörr et al., 2010). We first established that for NK9836 a significant effect of the growth phase of the parent batch cultures on the proportion of persisters it contained (χ^2^_5_ = 18.19, *p*< 0.001, n = 43); with more persisters in stationary parents than exponential parents (Figure 1B, S2. Table S1. See Supplementary Material for more details and Effects Plot and model estimates). This is in keeping with observations for other *E. coli* strains (Leszczynska et al., 2013; Luidalepp et al., 2011; Proenca et al., 2025).

**Figure 1.**
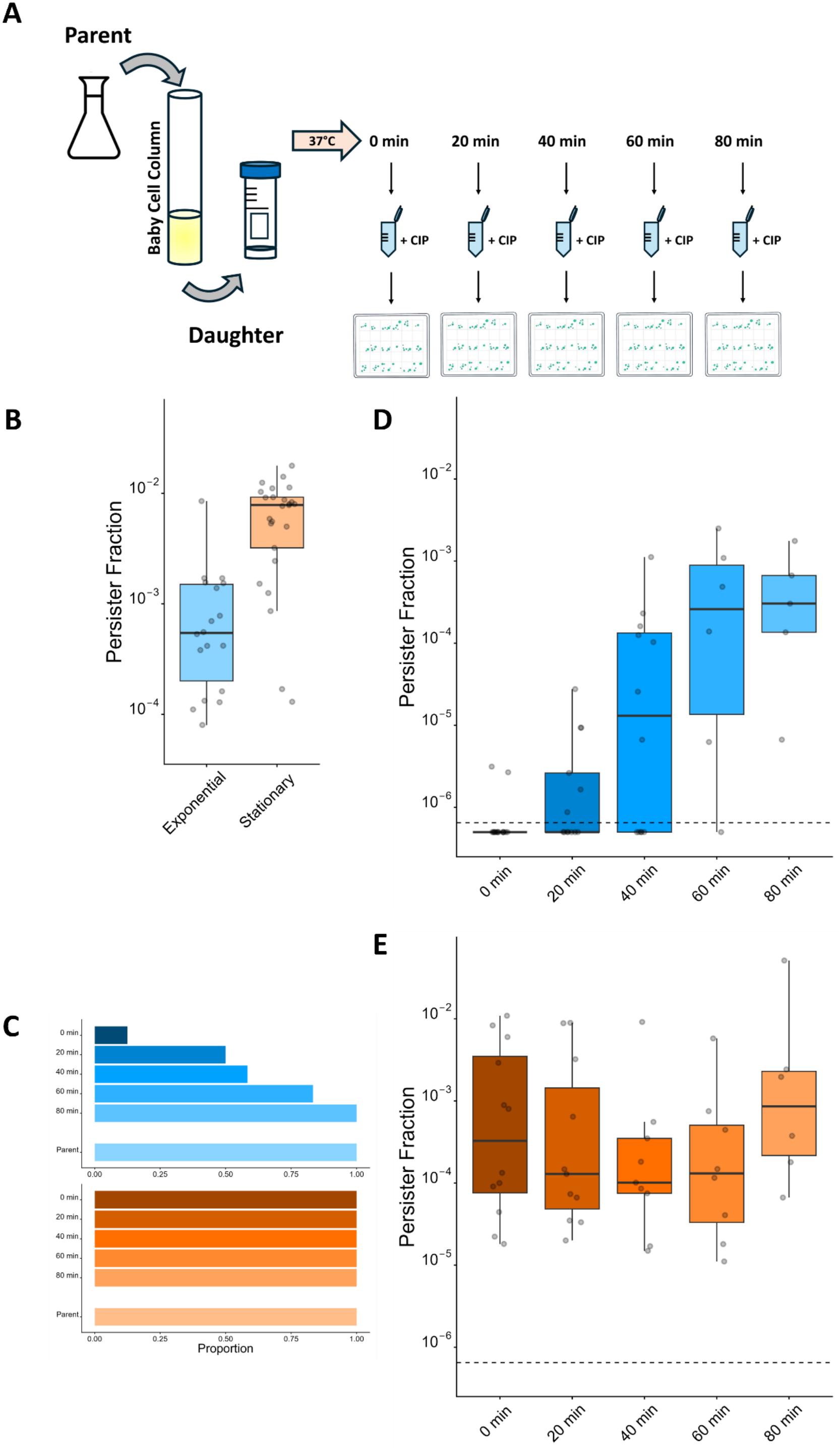
E. coli NK9386 persister fractions. **A**. New pole daughter cells were harvested from the E. coli Baby Cell Column (twice per run) and persisters enumerated over time. **B**. Persister fractions from batch parent cultures in the exponential phase and the stationary phase. There was a significant effect of growth phase on persister fraction (χ^2^_5_ = 18.19, p = 1.99e^-5^, n = 43) with a higher proportion in the stationary phase. **C**. Proportions of replicates with culturable persister fractions from daughter cells. Persister fractions of **D**. exponential daughters and **E**. stationary daughters as they age. Across the two sets of daughter cells there was a significant interaction between parent growth phase and time (χ^2^_14_ = 22.91, p = 1.32e^-4^, n = 104). Limit of detection (dotted line) = 199 CFU/mL, points below this limit are representative of replicates where no viable bacteria were recovered in persister assays. See Supplementary Figure S2-4 for post hoc comparisons.

With this confirmation of the relationship between growth phase/population age and the ability of the strain to produce persisters, we examined the persisters fraction in daughter cells. In most of the biological replicates (14/16), we could not recover viable bacteria from exponential phase daughters after ciprofloxacin treatment (LOD 199 CFU/mL) (Figure 1C). This contrasted with stationary phase daughters where all replicates produced persisters (12/12). We further incubated the daughter cells at 37°C post-harvesting and monitored the development of the persister fraction within the homogenous populations by taking aliquots for ciprofloxacin exposure at 20 min intervals for 80 min (before cell division, see Supplementary Material).

We then examined the relationship of persister fraction in daughter cells according to whether the parent population was in the exponential or stationary phase along with the effect of time/age on the daughter populations. To do so, we tested for the interaction between time and parental phase on the persister fraction in daughter populations only. There was a significant interaction between time and parental phase on the proportion of persisters in the daughter cells (χ^2^_14_ = 22.91, *p* < 0.001, n = 104) meaning that the temporal dynamics of persister presence differed according to the growth phase of the parental population. More precisely, in daughters from exponential phase parents, the fraction of persisters increased over time, each time point being higher than the previous one until 60 min (Figure 1DE, S3. Table S2).

In contrast, the fraction of persisters in stationary daughters started at a much higher level than in exponential daughters and remained unchanged as the cells aged until 80 min when the fraction increased (Figure S3). We can also see from these analyses a significant difference in persister fraction between daughters whose parents were in the exponential phase and daughters whose parents were in stationary phase immediately after cell division despite being chronologically the same age (0 min time points in Figure S3) (Figure 1DE, S3. Table S2).

Given the differences seen in persister formation along time between growth phases of the batch cultures and our prediction that new pole daughters would differ from their parents, we then investigated when the persister fraction of daughter cells “catches up” with the persister fractions of their parental population (Figure 1DE, S4. Table S3). We separately analysed the daughters from exponential or stationary phase parents with their parental population. Within the daughters and parents from the exponential phase treatment, model selection showed an effect of time on the proportion of persisters detected in the population (χ^2^_10_ = 53.36, *p* < 0.001, n = 70). Namely, there were significantly fewer persisters in the newly collected daughter cells (0 min) than in the parent population, unsurprising given that in the majority of 0 min exponential daughter cultures, persisters could not be detected. Daughter cells at 20 min and 40 min also showed a lower persister fraction than their parent population. By 60 min there were no longer differences between these daughters and their parents (Figure 1D, S4A. Table S3).

In contrast, while daughters from stationary phase parents also showed differences in persister fraction compared to their parent population over time (χ^2^_10_ = 22.29, *p* < 0.001, n = 77), persisters were always present, and the magnitude of the difference between parents and daughters was much smaller than in daughters from exponential phase parents. There were significantly fewer persisters in daughters than their parents until 80 min at which point daughters and parents were no longer different (Figure 1E, S4B. Table S3). Overall, these results demonstrate relationships between age and persistence at the level of the growth phase of batch cultures, of daughters and their parents and between daughters depending on the age of their parents, whereby in each case the younger party consistently produced a lower persister fraction than the older party.

### Inheritance of protein aggregates does not explain persister formation

Asymmetric cell division is the determinant of differential aging among isogenic *E. coli* populations. Included in this asymmetric segregation are protein aggregates which have a demonstrated relationship with persister formation (Leszczynska et al., 2013). We tested this relationship for our focal strain (*E*. *coli* NK9386) using MOPS buffer as has previously been described with MOPS reducing protein aggregation in *E*. *coli* cultures (Kwiatkowska et al., 2008; Leszczynska et al., 2013).

We first tested how the addition of MOPS affected the persister fraction in the parent populations. Model selection did not retain an interaction between growth phase and the MOPS treatment (presence/absence), which indicates that the effect of MOPS on the persister fraction is similar between parental phases (Figure 2A, S5. Table S4). MOPS did however affect the persister fraction as a simple effect (χ^2^_7_ = 90.70, *p* < 0.001, n = 86) with significantly fewer persisters when MOPS was present than when MOPS was absent. Consistent with our previous results, parental phase did affect the persister fraction (χ^2^_7_ = 32.09, *p* < 0.001, n = 86) with more persisters in the stationary phase than exponential.

**Figure 2.**
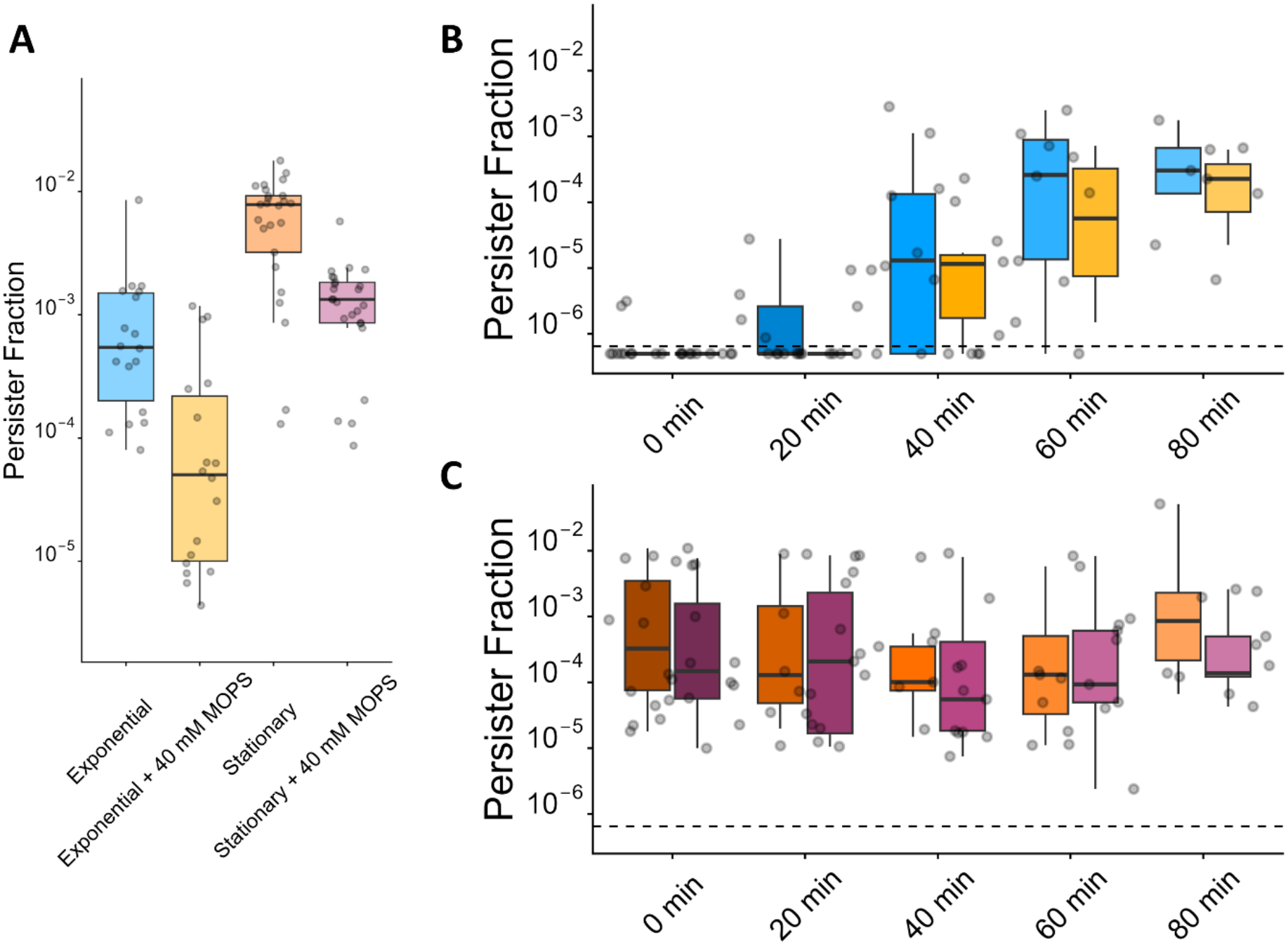
E. coli NK9386 persister fractions with 40 mM MOPS. **A**. Persister fractions from parent cultures in the exponential phase and the stationary phase. Both MOPS (χ^2^_7_ = 90.70, p < 2.2e^-16^, n = 86) and parental growth phase (χ^2^_7_ = 32.09, p = 1.48e^-8^, n = 86) had a significant effect on persister fraction, with MOPS reducing the proportion of persisters, and daughters from stationary phase parents having more persisters (see Supplementary figure S5 for post hoc comparisons). Persister fractions of **B**. exponential daughters and **C**. stationary daughters as they age, with or without 40 mM MOPS. Parental growth phase ( χ^2^_14_ = 33.84, p = 5.98e^-9^, n = 172) and time point (χ^2^_14_ = 33.14, p = 1.11e^-6^, n = 172) both retained their significant impacts on persister fractions as did the interaction between the two (χ^2^_14_ = 28.63, p = 9.29e^-6^, n = 172) but there was no interaction with MOPS. Limit of detection (dotted line) = 199 CFU/mL, points below this limit are representative of replicates where no viable bacteria were recovered in persister assays.

We therefore reasoned that, for the exponential daughters in which persisters were absent but which develop persistence over time/age, addition of MOPS at 0 min would prevent the persister sub-population from developing, should protein accumulation and aggregation be the driver of that process as the cells age. We analysed daughter cells of both the exponential and stationary phase parents together and tested for the interaction between time, parental phase and MOPS treatment on the persister fraction (Figure 2BC, S6. Table S5). Model selection did not retain a significant effect of the MOPS treatment either as a simple effect or in an interaction. Consistent with our earlier daughter-only analyses, model selection retained the interaction between the phase of parent and time (χ^2^_14_ = 28.97, *p* < 0.001, n = 172), with fewer persisters in daughters of exponential phase parents which increase over time, than daughters of stationary cells which are comparatively constant over time. These results show that for the newly divided daughter cells, the persister phenotype is not explained by the transmission of protein aggregates during cell division, nor was not an explanatory factor in the development of persistence with age of our daughters (Figure 2BC, S6. Table S5).

### Respiratory metabolism and age-dependent persister formation

With our identification of a population of cells with undetectable persistence levels and the absence of any effect of protein aggregates on their ability to develop persistence, we sought to uncover the origins of the persister fraction. We sequenced the transcriptomes of the daughter cells whose populations were unable to form a persister sub-population (exponential daughters at 0 min) as well as their direct biological counterparts which did form persisters (exponential daughters at 60 min and their parents). We also sequenced the equivalent cultures from the stationary phase (0 min, 60 min and parents), all of which form a persister fraction.

In order to identify candidate pathways which could explain the emergence of the persister phenotype, we performed 3 directly relevant comparisons: between daughters of the exponential phase at 0 min and themselves at 60 min (from no persisters to a “normal” persister fraction in homogenous populations), between daughters of the exponential phase at 0 min and their parents (from no persisters to a “normal” persister fraction in heterogenous populations) and between daughters of the exponential phase at 60 min and their parents (same persister fraction). We looked for KEGG pathways which were detected as being differentially enriched in the absence of persisters but were not represented in contrasts between persister containing populations. In this manner we identified 3 KEGG pathways which had significantly lower expression in non-persister forming cells; eco00020, eco0190 and eco02040 (*padj* < 0.005) (Figure 3A. Table S6). KEGG eco02040 is the pathway for flagellar assembly so its enrichment was expected given the nature of the Baby Column technique and was similarly found down-regulated in stationary daughters at 0 min compared to itself at 60 min. The two other pathways identified were citric acid cycle (eco00020) and oxidative phosphorylation (eco0190) both of which were significantly down regulated in exponential daughters at 0 min compared to themselves at 60 min and compared to exponential parent transcriptomes (*padj* < 0.001, for each. Figure 3A). No differences were seen in the expression of these pathways between exponential daughters at 60 min their parent populations.

**Figure 3.**
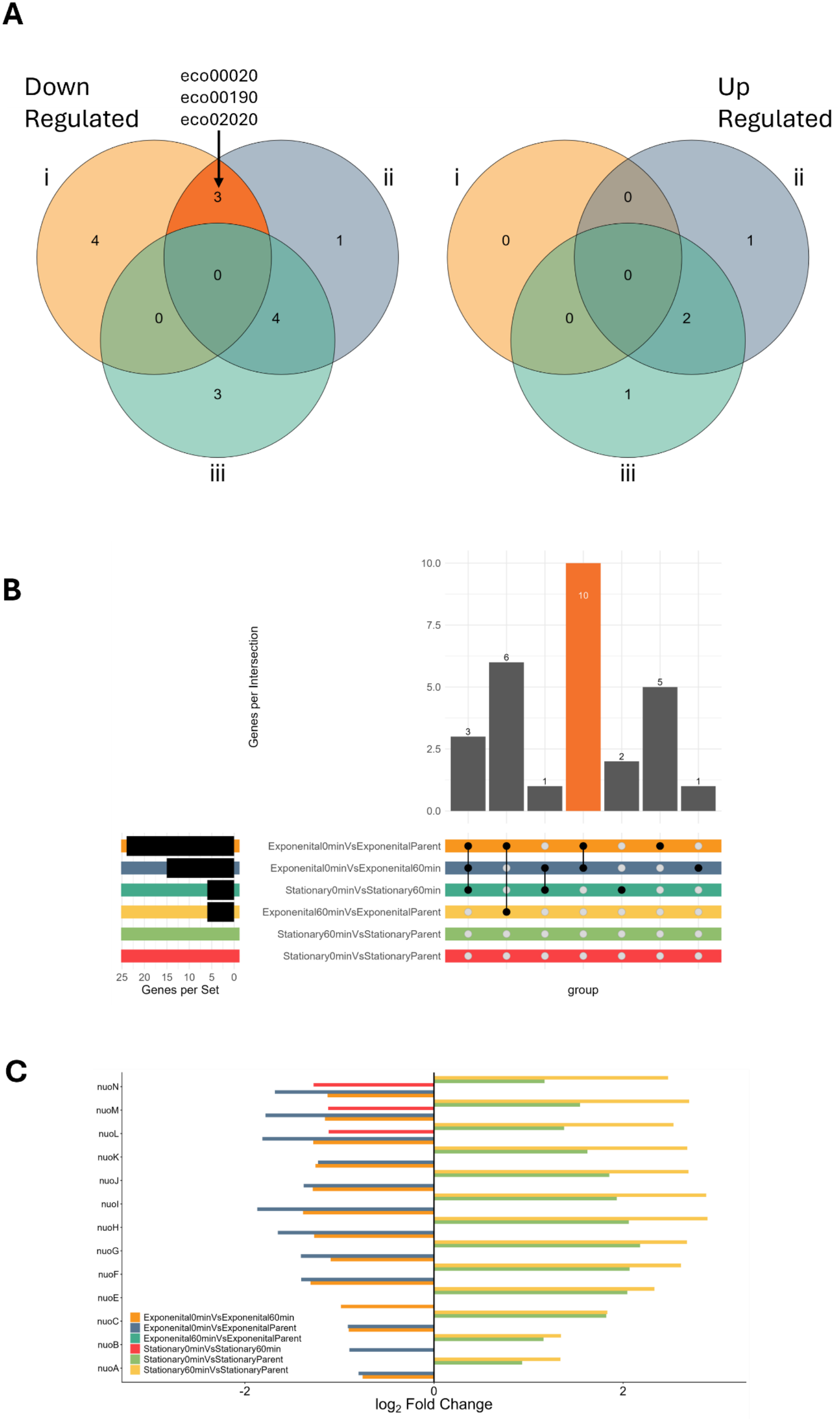
Transcriptomics of E. coli NK9386 daughters and parents **A**. Venn Diagrams of significantly down- and up-regulated KEGG pathways in pairwise analyses of **i**. exponential daughters at 0 min vs at 60 min, **ii**. exponential daughters at 0 min vs their parents and **iii**. exponential daughters at 60 min vs their parents. Only 3 pathways were commonly differentially expressed among the non-persister producing samples; exponential daughters at 0 min. Pathways eco00020 (citric acid cycle), eco00190 (oxidative phosphorylation) and eco02040 (flagellar assembly) were significantly downregulated (black) (padj > 0.001). **B**. UpSet Plot of intersecting down-regulated genes of eco00190 across our pairwise comparisons of groups (padj > 0.001). Total numbers of genes significantly changed in each comparison are seen on the left (horizontal black bars) while the intersections between those comparison are displayed in the histogram above. Orange bar is the intersection of genes down-regulated in the samples where persisters were absent. **C**. Fold Change of expression of the nuo operon genes across pairwise comparisons (padj > 0.001).

To decipher whether these changes were also present in all newly divided cells – and not simply signatures of new pole cells – we looked at the same groups for stationary phase daughters and parents, all of which form persisters. For eco00020, there were no differences between stationary daughters at 0 min and 60 min or between them and their stationary parents, nor was there any difference between stationary daughters at 60 min and parent cells. For pathway ec00190, no difference was seen between stationary daughters at 0 min and at 60 min and no differences between 0 min daughters and stationary parents. Significant enrichment was seen between stationary daughter cells at 60 min and their parents, however, in contrast to the results in exponential cells, this system was up-regulated in daughters of stationary cells (*padj* > 0.001). Altogether, we saw that the only population where pathways eco00020 and ec00190 were significantly down-regulated were exponential daughters at 0 min, which were the only populations without a persister fraction.

Pathway eco00020 contains 29 genes and ec00190 contains 43. Within each we again looked for matching patterns of differential expression (significance and direction) to decipher salience for persister formation for individual genes. In eco00020, 8 genes were commonly significantly down regulated between exponential daughters at 0 min and themselves at 60 min or between exponential daughters at 0 min and their parents but unchanged between 60 min and parent exponential cells. Those were *sucABCD*, *icd*, *mdh* and *frdBA*. However, *sucBCD* and *icd* were also significantly down regulated between stationary daughters at 0 min and 60 min both of which produced persisters at the same rate despite their age differences, while *frdBA* is common to both eco00020 and ec00190.

We therefore focused on the 43 genes of eco00190, looking at the intersections of down-regulated genes between our pairwise comparisons (Figure 3B. Table S7). As with the KEGG analysis our primary comparisons of interest were changes between non-persister formers which produced persisters with age. Ten genes from ec00190 were found exclusively downregulated in non-persister forming samples (exponential daughters at 0 min). Eight of those 10 genes were found to be from the same operon, the *nuo* operon, and those were *nuoKJIHGFCA* (the remaining 2 genes were *frdBA*) (Figure 3C. Table S7). This operon (*nuoNMLKJIHGFEDCBA*) encodes the NADH/ubiquinone oxidoreductase system (also known as respiratory complex I) and is involved in proton movement and energy generation and, importantly, genes of the *nuo* operon have been implicated in persister formation before (Van den Bergh et al., 2022). The genes of the nuo operon are divided among the membrane unit (*nuoNMLKJHA*) and cytoplasmic unit (*nuoIGFEDCB*) of the system and the genes we found down-regulated in the persister free populations came from both arms, indicating a broad down-shift of respiratory complex I in daughters which did not produce persisters.

To investigate the *nuo* operon as the potential origin of the persister fraction in *E. coli*, we grew our strain in the presence of Zn^2+^ – which has been shown to reduce the operation of respiratory complex I (Schulte et al., 2014) – and tested the persisters produced by the parental cultures. We found no interaction between presence of Zn^2+^ and parental phase on the persister fraction meaning that the effect of Zn^2+^ is similar between the two types of daughter cells, but we did find a significant effect of the presence of Zn^2+^ (χ^2^_8_ = 10.23, *p* < 0.001, n = 68) and growth phase (χ^2^_8_ = 42.82, *p* < 0.0001, n = 68) on the persister fraction (without any growth defects) (Figure 4, S8. Table S8). Presence of Zn^2+^ resulted in a significant reduction in the persister fraction, and as previously observed, daughters from stationary phase parents had a higher persister fraction than daughters from exponential phase parents (Figure S8. Table S8). These results support the evidence provided by our transcriptomics that the *nuo* operon and respiratory complex I plays an important role in the production of persisters by *E. coli* and its expression in the origin of the persister fraction in daughter cells.

**Figure 4.**
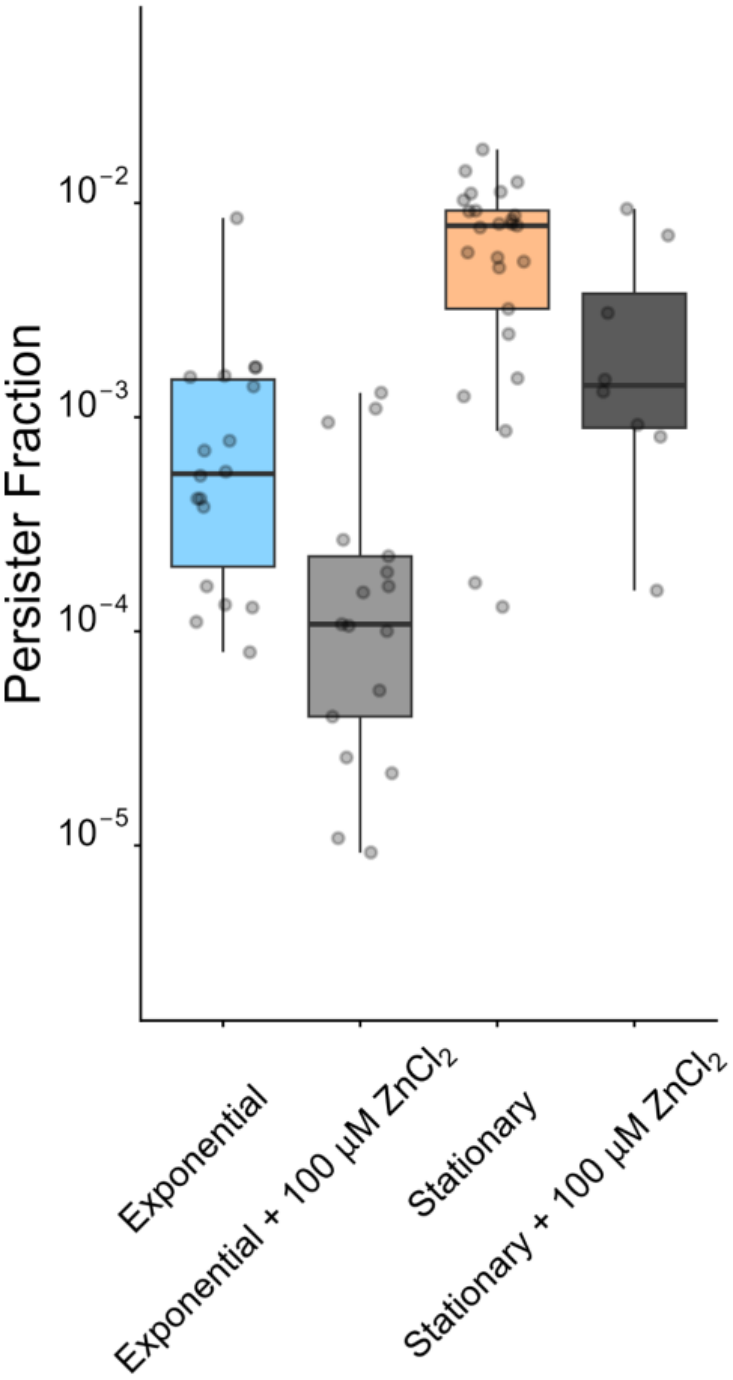
E. coli NK9386 persister fractions with 100 µM ZnCl_2_. Growth in the presence of 100 µM ZnCl_2_ had a significant effect on the fraction of persisters in batch cultures (χ^2^_8_ = 10.23, p = 0.0013, n = 68), as did parental growth phase (χ^2^_8_ = 42.84, p = 5.94e^-11^, n = 68).

## Discussion

We examined the role of cell age and aging on the ability of *E. coli* to produce phenotypically antibiotic recalcitrant persister cells. In batch cultures, our strain (chosen to reproduce the Baby Cell Column) showed the same relationship seen in other *E. coli* strains with cultures in the stationary phase of growth producing more persisters than cultures earlier in their growth. We then produced isolated populations of synchronised and age-controlled new pole daughter cells to further dissect the age/persistence relationship in two ways; the effects of age in parent-daughter relationships and the effects of (parent) age between daughters. We found that new pole daughters immediately upon cell division produced fewer persisters than their parents, in both the exponential phase and the stationary phase. Strikingly, we saw that the persister fraction was almost entirely absent in the new pole daughters of exponential parents, the youngest cells we used across the study. Unsurprisingly, given this observation, there were also fewer persisters in these exponential daughters than in their stationary phase equivalents even though the cells themselves were of identical age. These results show a distinct relationship between age and persistence and in each case tested (parent to parent, parent to daughter and daughter to daughter) that relationship was consistent; older cells produced more persisters.

The lowest observed rate of persistence we found was in the cells expected to carry over the least amount of cellular damage from the previous generation; young new pole daughters of young cells (i.e. our exponential daughters at 0 min). We saw that all newly produced, and therefore relatively biologically replenished, daughters had a lower persister fraction than their parents. And we found that new pole daughters of the same age differed in their persister fraction depending on the age of their parent culture (exponential or stationary) in the way we would expect based on *E. coli* aging; daughters of older parents with less efficient segregation processes had more persisters. This relationship has been demonstrated previously in *E*. *coli* (Proenca et al., 2025).

We then tested the link that has been previously drawn between the persister fraction/age/protein aggregates in other *E*. *coli* strain, in our system. When we disrupted the protein aggregates in our batch cultures, we saw a reduction in persisters in our *E. coli* strain, in agreement with previous reports on *E. coli* cultures and highlighting the role of protein aggregation in heterogenous cultures (Govers et al., 2018; Kwiatkowska et al., 2008; Leszczynska et al., 2013; Luidalepp et al., 2011). We saw no effect of protein aggregate disruption on persisters fraction in daughter cells or on the development of persisters in daughter populations. Persister fractions still developed in daughters from exponential phase parents when we prevented aggregates from forming while in daughters from stationary phase parents we found no difference with or without MOPS on their persister fractions at any timepoint. While MOPS has a demonstrated relationship to protein aggregate disruption, there is a possibility that MOPS-associated changes in antibiotic persistence cannot be attributed exclusively to reduced protein aggregation and may instead reflect broader physiological alterations. Regardless, an effect of MOPS demonstrated here and previously on batch cultures, was absent in our daughter cells. This means that the persister phenotype in our setting cannot be solely attributed to the formation of protein aggregates in cells.

Using transcriptomics and experimental addition of Zn^2+^ we identified respiratory complex I as a potential target for anti-persister treatments, particularly as our result was achieved without the use of persister triggering or manipulation of the cells prior to RNA sequencing and comparisons. The discovery that the persister fraction was functionally absent in the daughter of the exponential phase but developed as the cells age allowed the opportunity to decipher the origins of persisters (as protein accumulation was not the trigger). A role for respiratory complex I in persistence has previously been demonstrated via experimental evolution, where the *nuo* operon of the system (which we found to be down-regulated in persister-free cells) was shown to be a broad target for mutations resulting in a larger persister fraction (Van den Bergh et al., 2022).

While it wasn’t the main focus of this study, the absence of an effect of our MOPS assay on stationary daughters also allowed us to examine our transcriptomic data for mechanistic clues. The same unbiased approach to KEGG enrichment didn’t reveal any broad pathway enrichment in the manner of our exponential results (See Supplementary Material). We did note higher expression levels of genes *dnaJ*, *mqsA* and *relE* in populations with higher persister fractions – all of which have been implicated in increased persistence – however, this was a biased approach examining known persister-related genes (*padj* < 0.05. See Supplementary Material) (Keren et al., 2004; Sanchez-Torres et al., 2024; Vázquez-Laslop et al., 2006).

On their face, the results of aging in bacterial cells appear to produce negative outcomes for aging cells; accumulation of cellular damage, reduced gene expression, reduced growth rates and overall reduced fitness (Proenca et al., 2024). At the population level, our results help elucidate the evolutionary benefits of individual cell aging and, by extension, population heterogeneity. As we and others show, populations of older cells and progeny of older cells survive antibiotic treatment better than populations of mostly or purely young cells (Chao et al., 2016; Proenca et al., 2025; Shi et al., 2020). This highlights the benefits of a heterogenous and diversified population where individual cells are a mixture of new pole daughters (higher fitness, faster growth, fitter progeny but vulnerable to shocks) and old pole daughters (lower fitness, slower growth, less fit progeny but resistance to shocks) (Proenca et al., 2024; Steiner, 2021). Hence, population heterogeneity and phenotypic antimicrobial resistance are heavily influenced by population demography.

Persistence is also not solely linked to antimicrobial recalcitrance; starvation, temperature fluctuations, pH changes all effect persistence. Persister cells, generally less fit though they are, are more likely to survive these changes and propagate future lineages. Therefore, cell age is also a driver of evolution with persister cells serving as the reservoir for adaptions to the stress that killed their sister cells. This has already been demonstrated for antibiotic resistance (Van Den Bergh et al., 2016). The trade-off between persistence and growth and fitness is one worth making.

## Methods

### Bacterial strain and Media

*E*. *coli* strain NK9386 is a hyper-flagellated version of strain developed by Bates et al. (2005) and kindly provided by David Bates. The hyper-flagellation adheres the bacterial cells abiotic surfaces (in this case glass beads), holding them in place during division but allowing for (non-flagellated) daughters to be collected. The strain was stored at -70°C and revied on LB agar. Single colonies were inoculated into Mueller Hinton broth (MHB) and all assays were carried out in MHB.

### Ciprofloxacin Persister Assay

The proportion of persister cells within bacterial populations was enumerated by exposing bacteria to 2 mg/L of the fluoroquinolone antibiotic ciprofloxacin (MIC 0.125 mg/L) for 4 hours. Immediately before addition of ciprofloxacin the starting population size was established by serial dilution in phosphate buffered saline (PBS), spotting onto LB agar and colony counting. After addition of antibiotic, samples were incubated at 37°C for 4 hours. Following incubation samples were washed twice in PBS and viable bacteria were enumerated, in the same manner as before including the undiluted samples (for a limit of detection of 199 CFU/mL). The persister fraction of the bacterial population is the number of bacteria surviving the ciprofloxacin treatment divided by the starting population.

The persister fraction of the parent *E. coli* NK9386 in batch cultures were established using a starting population of ∼ 1e^7^ in order to align with the average output of the baby cell column with dilutions carried out in fresh MHB. Parent persister fractions were measured for the exponential phase at 3 and 6 hr (beginning and end of the exponential column) and for the stationary phase at 18 and 21 hr (beginning and end of the stationary column) (see below for column details).

### Production of newly divided bacterial cells using the *E. coli* baby cell column

Adapted from the method of Bates et al. (2005) and using their hyperflagellated *E. coli* strain NK9386 daughter cultures of exponentially growing and stationary phase parent cultures were produced. For the exponential phase, 10 mL of an overnight culture of *E. coli* NK9386 grown in MHB was inoculated into 1 L fresh MHB in a 2 L polypropylene Erlenmeyer flask. The flask was incubated at 37°C for 2 hours with agitation at 200 r.p.m. Isopropyl β-d-1-thiogalactopyranoside (IPTG) was added to induce hyper-flagellation to a final concentration of 0.1 mM and the culture was incubated for a further 1 hour with reduced agitation (100 r.p.m.). For the stationary phase, 10 mL of an overnight culture of *E. coli* NK9386 grown in MHB was inoculated into 1 L fresh MHB in a 2 L polypropylene Erlenmeyer flask and incubated at 37°C for 17 hours with agitation at 200 r.p.m. followed by addition of IPTG (also 0.1 mM) and incubation for a further 1 hour with reduced agitation (100 r.p.m.).

In both cases, cultures were then centrifuged for 10 mins at 2500 x g, supernatant discarded and bacterial pellet resuspended and concentrated in 20 mL fresh pre-warmed MHB. The concentrated bacterial culture was combined with 10 g 150-212 µm glass beads and incubated statically for 15 mins at 37°C. The Baby Column set-up and all remaining steps took place inside an incubator at 37°C. The bacteria-bead mixture was loaded into an empty, pre-warmed XK-16 chromatography column and the column sealed. Using a peristaltic pump, fresh, pre-warmed MHB was delivered to the column at 10 ml min^-1^ for 10 mins to remove loosely attached bacterial cells. Pump speed was reduced to 5 ml min^-1^. To maximise bacterial output, bacteria were collected from the column at intervals equivalent to the generation time of *E. coli* NK9386 in MHB (∼ 42 mins). As noted by Bates et al. (2005) (and also observed by us) early timepoints of the column showed evidence of the parent cells in the harvested cultures. We, therefore, only used bacteria harvested at 84 mins (2 generation times after beginning the column) and 126 mins (the 3 generation times) in assays.

From homogenous cultures of newly divided cells harvested from the *E. coli* baby cell column an aliquot was treated immediately with ciprofloxacin, the remaining culture placed at 37°C and further aliquots taken for ciprofloxacin treatment at 20, 40, 60 and 80 min post-harvesting.

### Protein aggregate disruption with MOPS

Persister fractions were also measured in the presence of (3-(N-morpholino)-propanesulfonic acid (MOPS) at 40 mM, from Leszczynska et al., (2013). Samples were prepared as previously with cultures divided in 2 and 1 aliquot of each pair having MOPS added. The same conditions and timepoints were used, as above (MOPS at this concentration did not alter the strain growth rate. Figure S8).

### Transcriptomics

As with persister assays, daughters were collected from the Baby Cell Column at 84 and 126 min from each column run. After harvesting, daughter cultures were incubated at 37°C for a further 60 min. When producing daughters, parallel heterogenous parent cultures were also sub-cultured and grown from the same overnight culture (i.e. derived from the same single colony) and until they were, again, 3 and 6 hr old (exponential) or 18 and 21 hr old (stationary). Thus, every run of the Baby Cell Column for transcriptomics yielded 6 samples; 2 daughters at 0 min, 2 daughters at 60 min and two parent. The Column was run a total of 6 times for transcriptomics; 3 for exponential phase and 3 for stationary phase and total RNA extracted (TRIzol extraction, Zymo).

After ribosomal RNA depletion, cDNA libraries were prepared and sequenced via Illumina sequencing (Novogene). Raw data of fastq format were firstly processed through fastp software and annotated to the reference (*E*. *coli* MG1655) with Bowtie2 (Chen et al., 2018; Langmead and Salzberg, 2012). Mapped reads were counted with featureCounts and expected number of Fragments Per Kilobase of transcript sequence per Millions base pairs sequenced (FKPM) was calculated (Liao et al., 2014). Differential expression analysis for paired groups was performed with DESeq2 using negative binomial distribution (Love et al., 2014). The resulting P-value is adjusted with the Benjamini and Hochberg method to control the error discovery rate. The threshold of significant differential expression was padj ≤ 0.05 and log2(foldchange) ≥ 0.

### Respiratory complex I inhibition

Exponential (3 hr) and stationary (18 hr) cultures were grown in the presence of 100 µM ZnCl_2_ (Schulte et al., 2014). As before, ODs were adjusted to 0.01 in MHB also containing 100 µM ZnCl_2_ and persister assays performed as before (ZnCl_2_ at this concentration did not alter the strain growth rate. Figure S8).

### Statistics

All analyses and visualisations were performed with R version 4.6.2 (R Core Team, 2006). The persister fraction is expressed as number of CFUs after ciprofloxacin treatment divided by the number of CFUs without ciprofloxacin. After fitting several distributions, we decided to analyse this proportion with Generalised Linear Models fitted for an ordinated beta distribution. We performed these GLMs with the ‘glmmTMB’ package and using the ‘ordbeta’ family (Brooks et al., 2017; McGillycuddy et al., 2025).

We first analysed the fraction of persisters present in the parental cultures only according to the growth phase of the culture (exponential or stationary) and the time point of sampling in the column (start or end of the runtime of the column).

We then proceeded to analysing whether the evolution of the persister fraction over time differed in daughter populations according to the growth phase of their parent population. We could not do so in a dataset which contained the parental populations, as the design would not have been full-factorial. We therefore analysed the dynamic of the persister fraction in the daughter cells populations origination from parents in both growth phase in a model with persister fraction as a response variable, according to time (0, 20, 40, 60, 80 min) and parental growth phase (exponential or stationary) as explanatory variables.

We then wanted to explore how the persisters fraction in daughter cell populations related to the persister fraction in the parental cultures. We therefore analysed separately daughter cells coming from exponential or stationary growth phase alongside their corresponding parental populations.

In order to analyse whether the persister phenotype was dependent on the formation of protein aggregates in cells, we first analysed the effect of the addition of MOPS on the persister fraction in the parental populations, before moving on to the daughter populations.

The persister fraction was a response variable according to presence/absence of MOPS, growth phase and the time point (start or end of the runtime of the column) of sampling.

In all cases, we started from the most complex model including the interaction between variables and performed model selection based on the Akaike Information Criterion (AIC). The simplest/model with the lowest AIC was kept as the best model. Post-hoc comparisons were performed by comparing the overlap of the 95 % confidence intervals (95% CI) around the estimates of the models. 95% CIs were extracted using marginal effects (Arel-Bundock et al., 2024). Model-predicted estimates and 95% CIs are reported in Supplementary Material and are represented for comparisons in the Supplementary Material. Graphs were created using ggplot2 (Wickham, 2016).

## Acknowledgements

We are grateful to Audrey Proenca for useful discussions and manuscript feedback.

