## Supplementary Material for "Bacterial Cell Age and Antimicrobial Persistence"

**Supplementary Methods**

**Parental Persisters Across the Time Span of the Baby Cell Column**

The limitations imposed by the stability of the Baby Cell Column (after ~ 3 hr the bacteria-bead mixture begins to break down), meant that exponential and stationary daughters were harvested from separate column runs and that 3 hr elapsed between loading parent cultures into the column and the final daughter cell harvest, for each run. We therefore tested for the effect of culture age at the pertinent time points for the Baby Cell Column incubation period – for exponential (3 and 6 hr) and for stationary (18 and 21 hr) cultures – to capture the behavior of the strain while the daughter cells were being produced. The persister fraction of the parents did not change while the column was running for either exponential (between 3 and 6 hr) or stationary (between 18 and 21 hr) parents. This was supported by the model selection that did not retain an effect of time within the column as a factor, either alone or in interaction with the growth phase (Figure S9).

**Daughter Persisters Across the Time Span of the Baby Cell Column**

With 2 collection time points in each column run, we tested whether differences between these 2 daughter cultures drove any variance in our dataset. These time points were confounded with the parental phase and we could therefore not include it as a random factor in those analyses. However, when building the model for daughter analysis we could see that the variance caused by the collection time point was extremely low (1.86e^-31^). We therefore kept only the overall column run as a random factor (variance = 1.09) for daughter analyses (Figure S10).

**Growth Rates**

Bacterial growth was measured by optical density at 600nm (OD_600_) in the wells of a 96-well plate every 15 min for 22 hr in a platereader (H1 BioTek). Growth data was analysed using the growthcurver package for R (Sprouffske and Wagner, 2016). Mean generation time of the batch cultures of NK9386 was 43 (± 3) min and of exponential daughters was 95 (± 27) min.

**Persister Signatures in Transcriptomes of Stationary Daughters**

As with exponential daughters, we also examined differentially expressed KEGGs from stationary daughters (as MOPS was similarly not a factor in their persister fractions). We observed significant differences between in stationary daughters at 0 min and their parents and between stationary daughters at 60 min and their parents with no difference between the 0 and 60 min daughters (all groups comprised persisters, in contrast to exponential daughters). Therefore in stationary daughters we looking for signatures common to both daughter-parent comparisons but not the daughter-daughter comparison.

Two pathways were significantly down-regulated in both daughter sets compared to their parents but not between daughters; eco01120 (Microbial metabolism in diverse environments) and eco02024 (Quorum sensing) (*padj* < 0.001) (Figure S11). One pathway was up-regulated in the same set of comparisons, the Ribosome KEGG eco03010 (*padj* < 0.0005). However, differential expression of these 3 KEGGs was also seen in other comparisons our dataset; eco01120 was also down-regulated between exponential daughters (both 0 and 60 min) and their parents, eco02024 was also down-regulated between 60 min exponential daughters and their parents and eco03010 was also up-regulated between exponential daughters (both 0 and 60 min) and their parents (*padj* < 0.005).

We therefore investigated known persistence associated genes in the same comparisons (a biased approach compared to previously). This identified 3 genes which had higher expression in samples with significantly more persisters but where persisters were always preset in both parties; *dnaJ*, *mqsA* and *relE* (*padj* < 0.001) (Table S2). A partner of *dnaK*, *dnaJ* encodes a chaperone protein and is involved in preventing protein aggregation and its over-expression has been associated with increased persistence (Vázquez-Laslop et al., 2006). As part of the MqsR/MqsA toxin–antitoxin (TA) system, *mqsA* is the antitoxin component and its up-regulation has been described in persisters (Sanchez-Torres et al., 2024). From the RelBE TA, *relE* encodes the toxin portion and again its over-expression has been associated with an increase in persistence (Keren et al., 2004).

**Supplementary Figures**

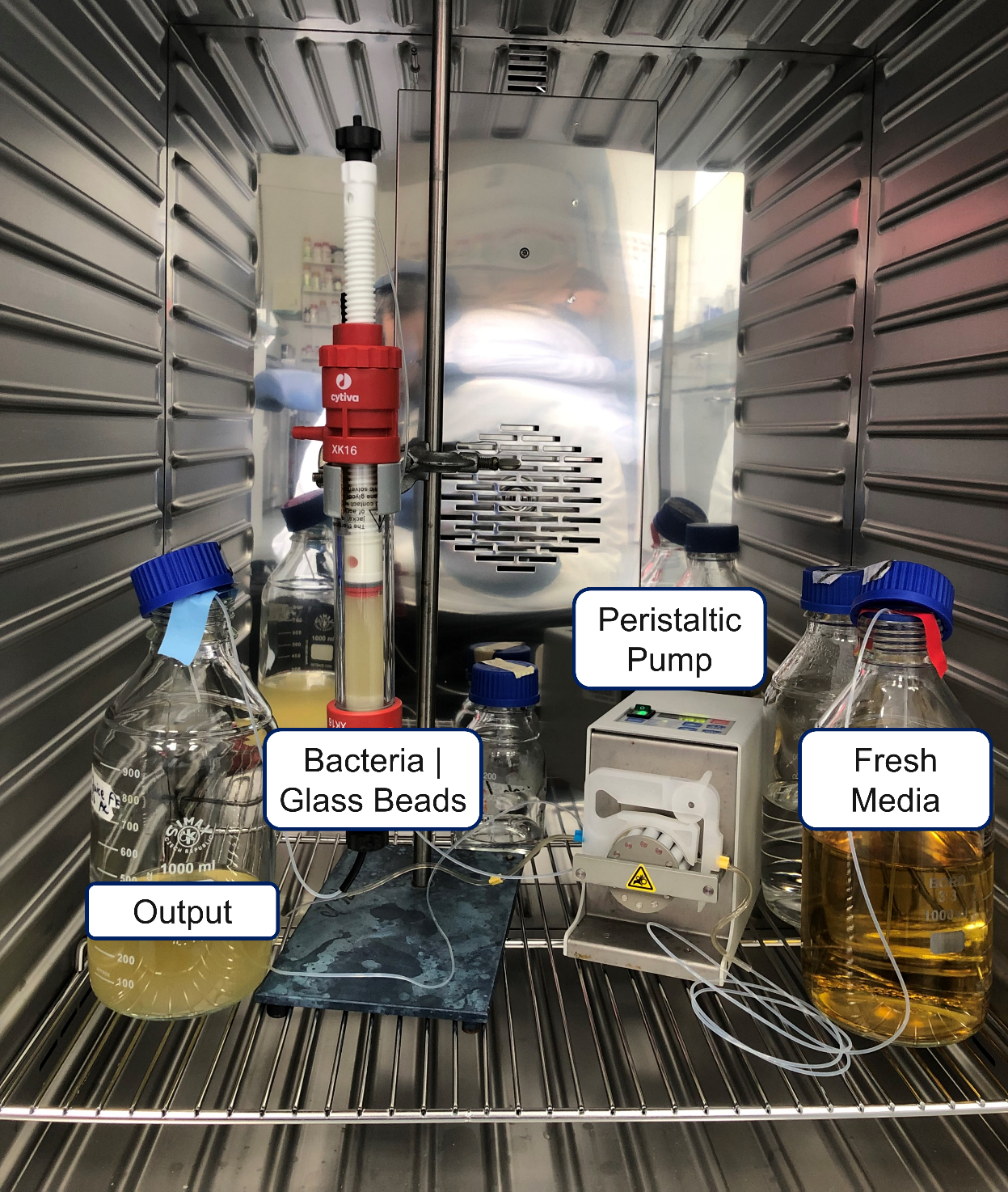

Figure S1. Our E. coli Baby Cell Column Setup inside a 37°C incubator.

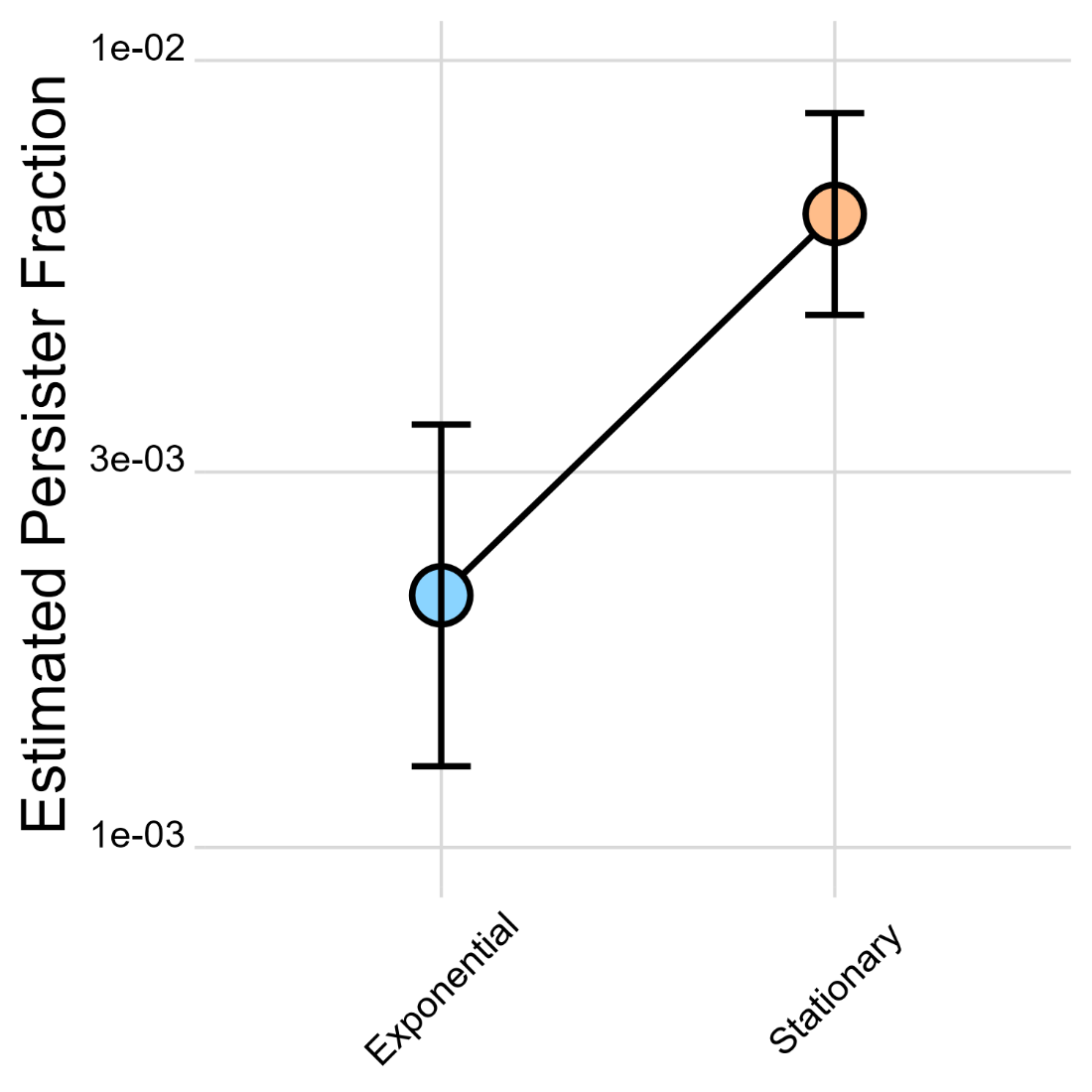

Figure S2. Effects plot of analysis of Parent cultures for the significant effect of growth phase on persister fraction (χ^2^_5_ = 18.19, p = 1.99e^-5^, n = 43). Estimates with 95% confidence intervals.

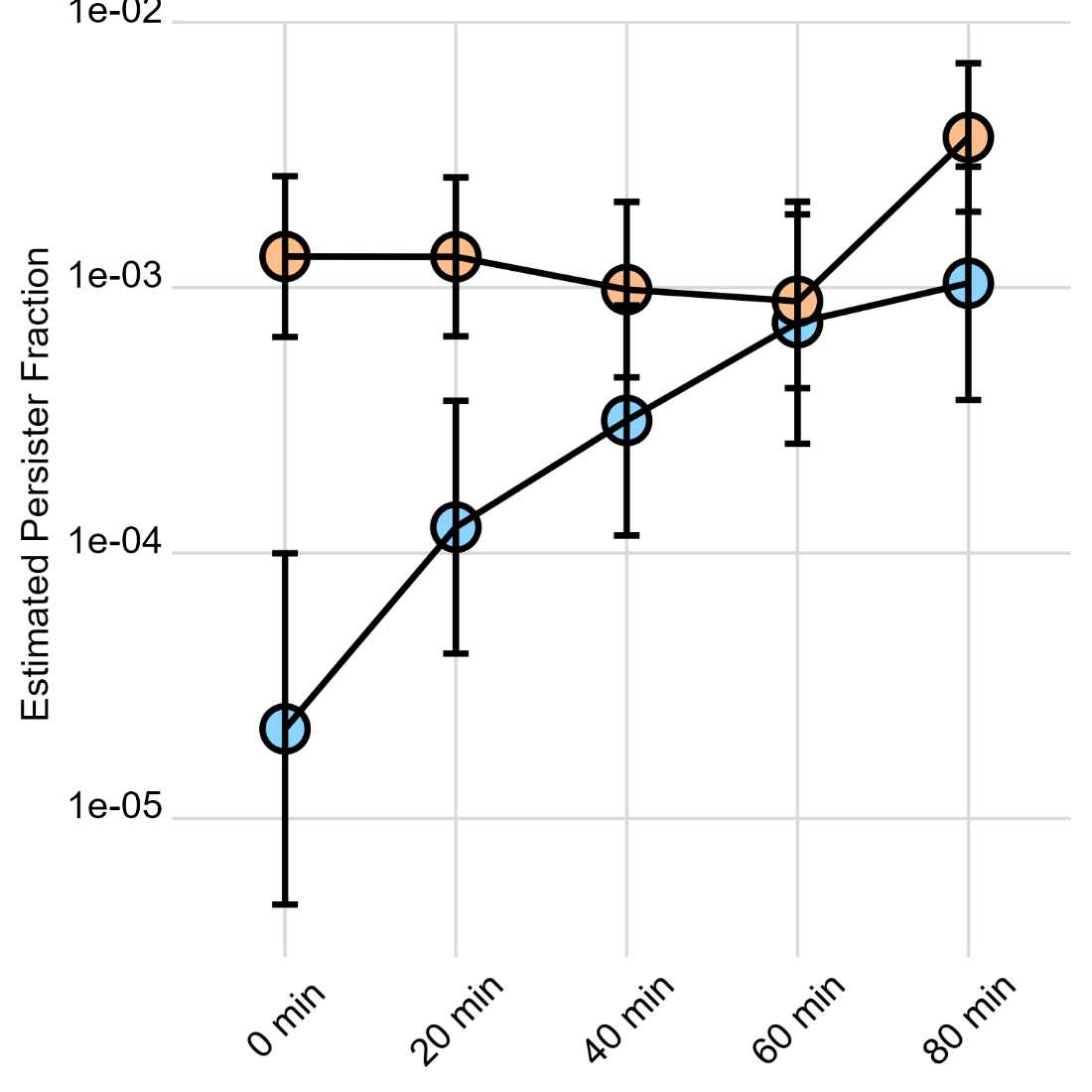

Figure S3. Effects plot of analysis of Daughter cultures only for the significant interaction between phase and time (χ^2^_14_ = 22.91, p = 1.32e^-4^, n = 104). Estimates with 95% confidence intervals.

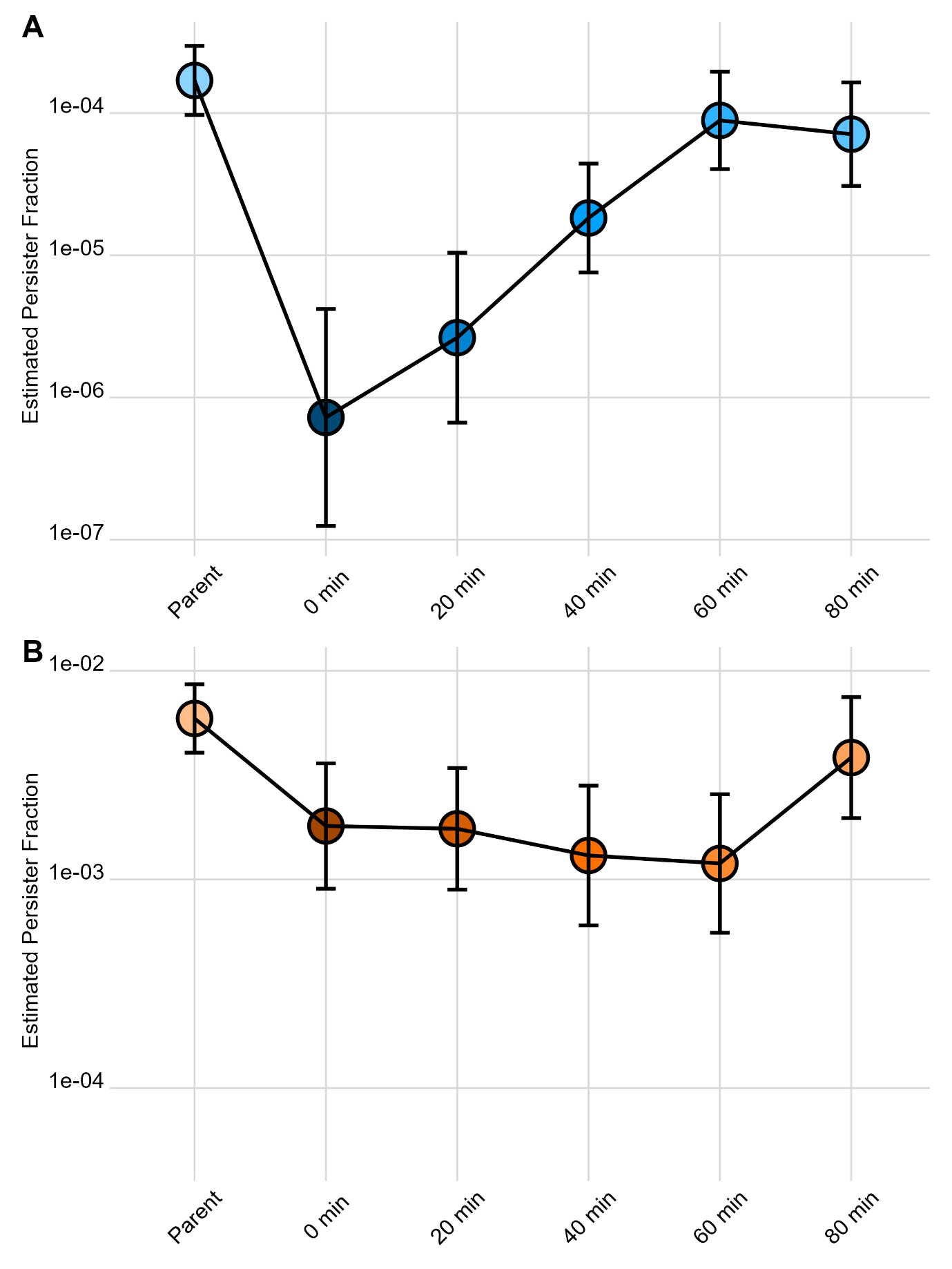

Figure S4. Effects plot of analysis of Daughter cultures with their Parents of **A**. Exponential phase where there was a significant effect of time (χ^2^_10_ = 53.36, p < 0.001, n = 70) on the persister fraction and **B**. Stationary phase where there also was a significant effect of time time (χ^2^_10_ = 22.29, p < 0.001, n = 77)on the persister fraction. Estimates with 95% confidence intervals.

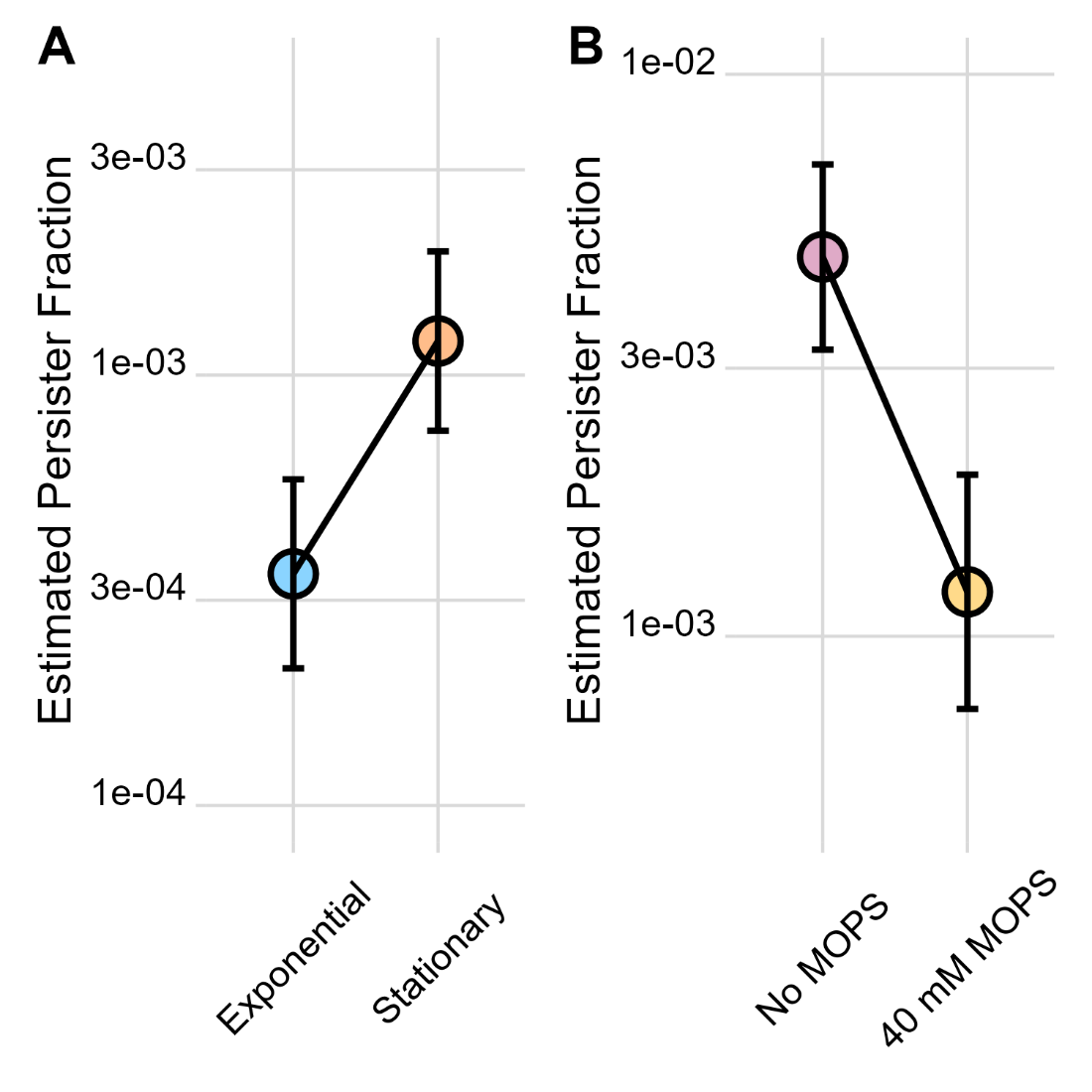

Figure S5. Effects plot of analysis of Parents with and without 40 mM MOPS for **A**. the significant effect of growth phase (χ^2^_7_ = 32.09, p = 1.48e^-8^, n = 86) **B**. and the significant of MOPS on the persister fraction (χ^2^_7_ = 90.70, p < 2.2e^-16^, n = 86). Estimates with 95% confidence intervals.

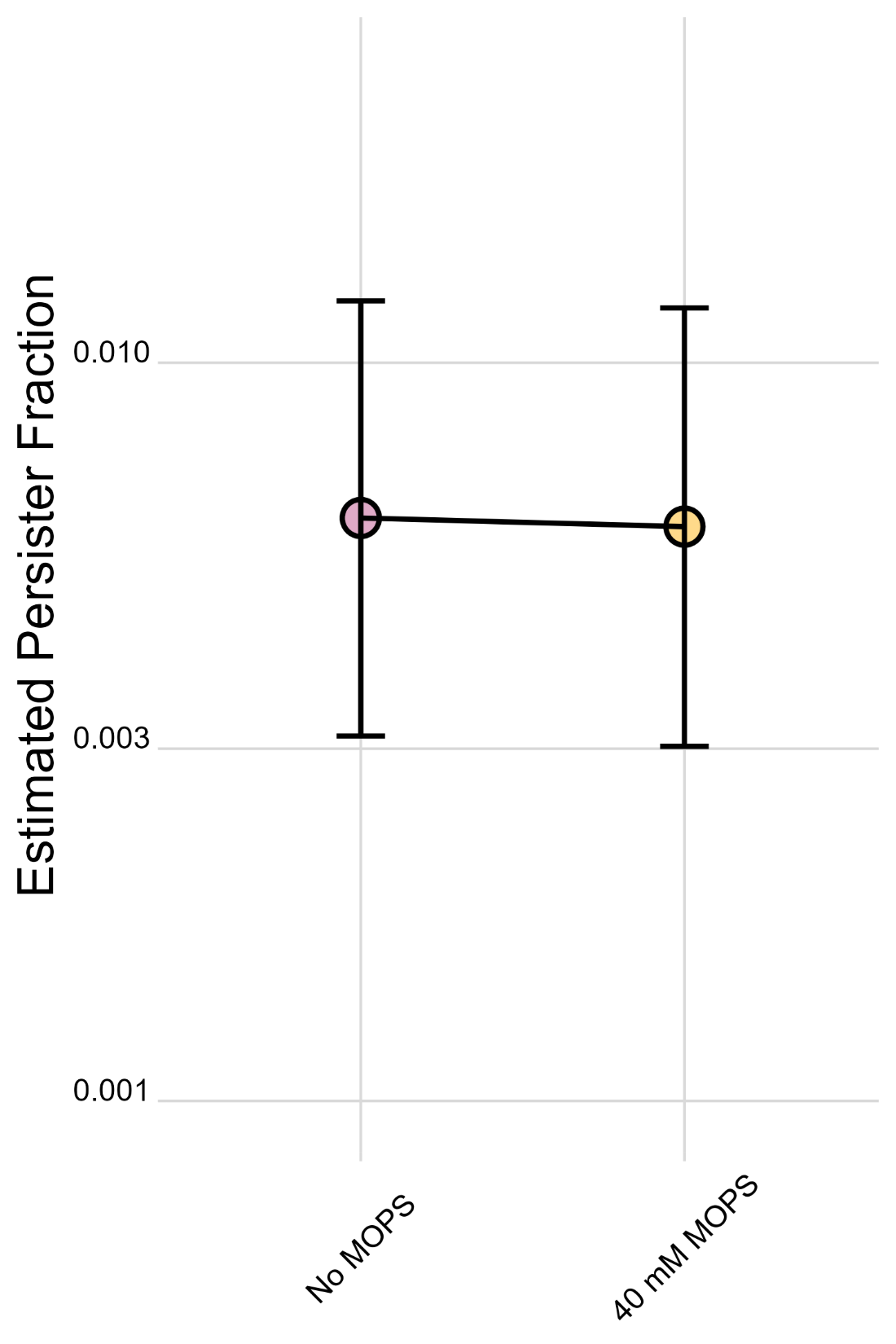

Figure S6. Effects plot of the effect of 40 mM MOPS on daughter persister fractions (ns).

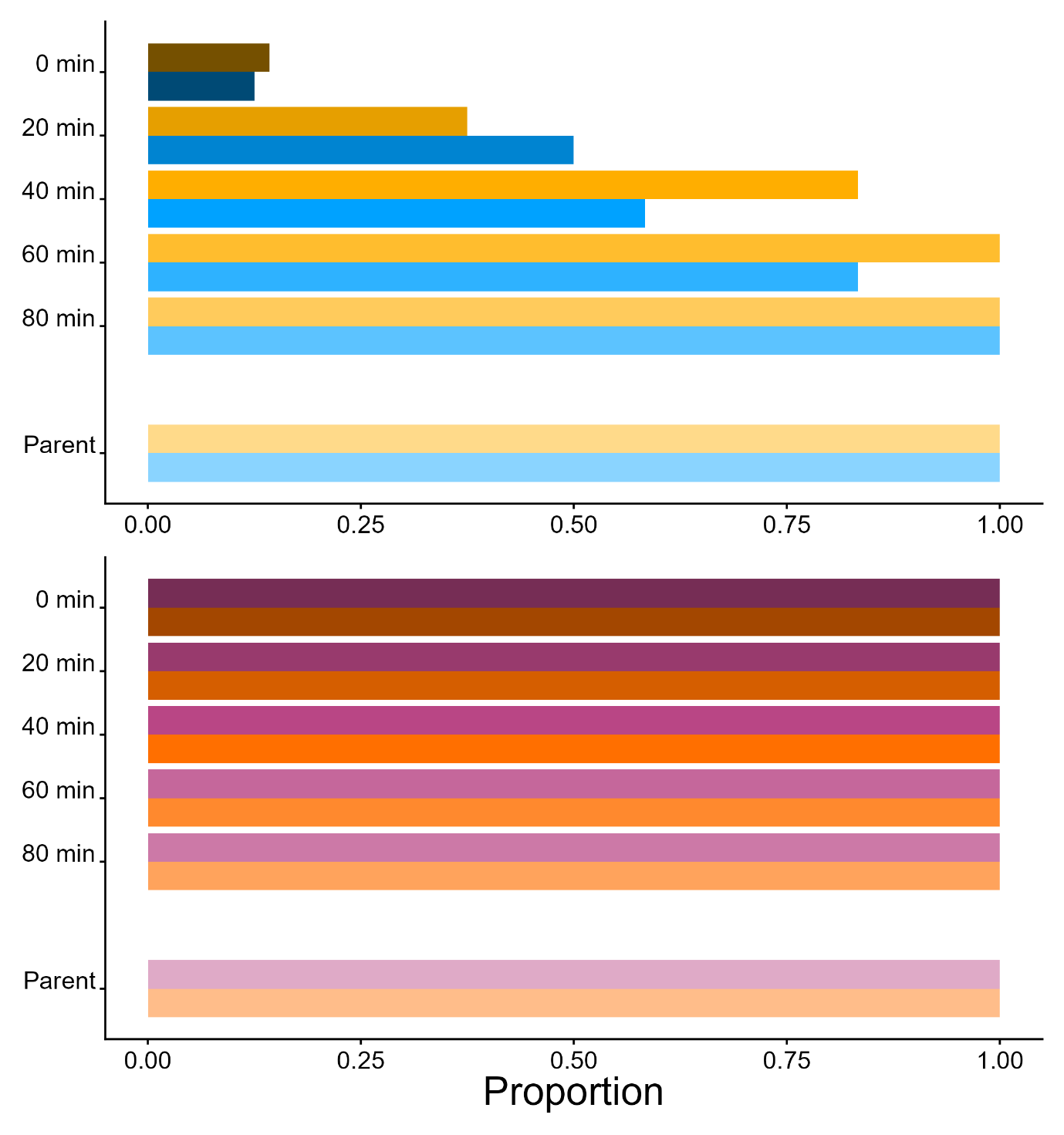

Figure S7. Proportions of biological replicates tested in which persisters could be enumerated without or with 40 mM MOPS over time for **A**. exponential daughters and **B**. stationary daughters.

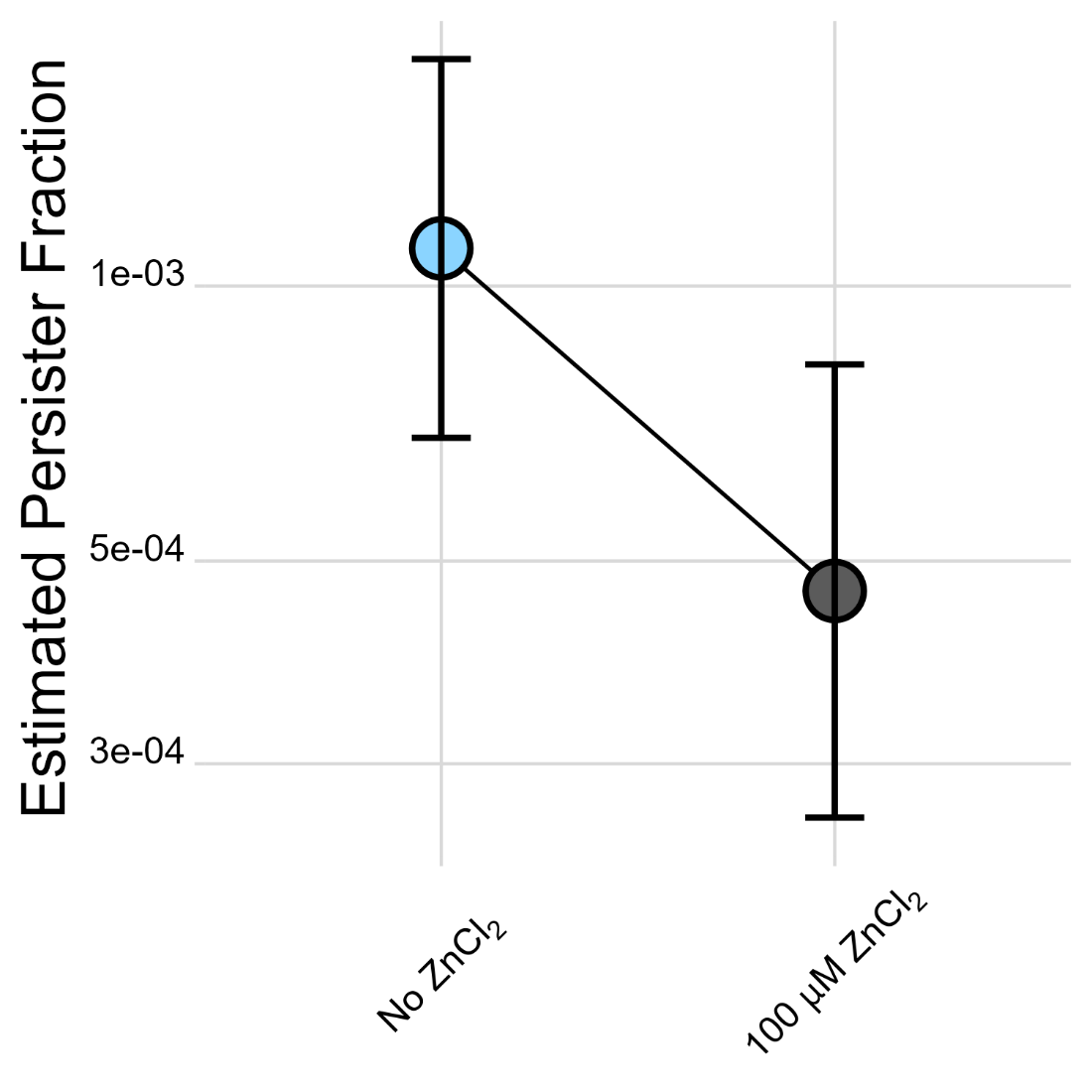

Figure S8. Effects plot of analysis of Parents with and without 100 µM ZnCl2 for the significant effect of ZnCl_2_ (χ^2^_8_ = 10.23, p = 0.0013, n = 68). Estimates with 95% confidence intervals.

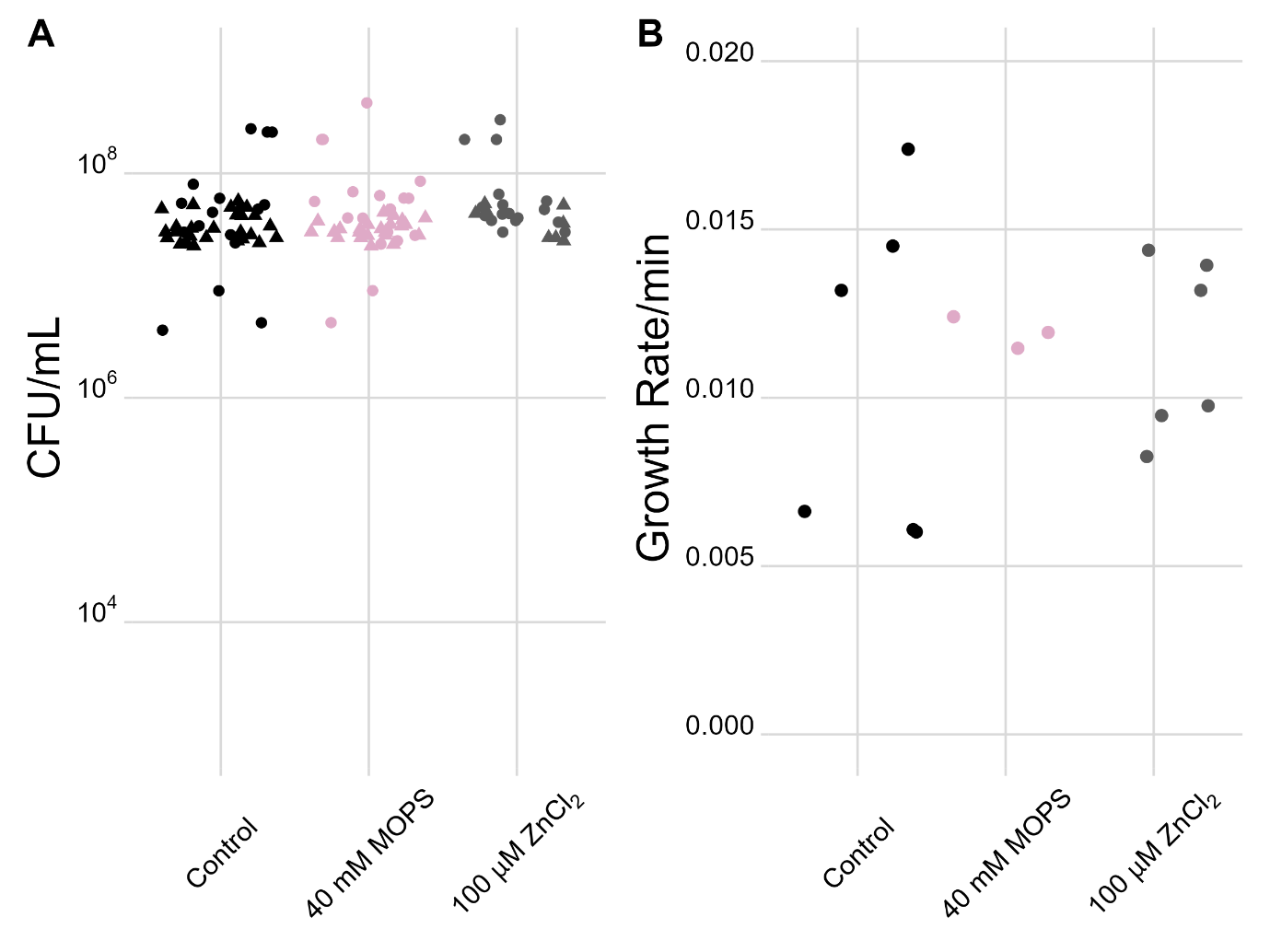

Figure S9. Viability and growth of NK9386 in the presence of 40 mM MOPS and 100 µM ZnCl_2_.

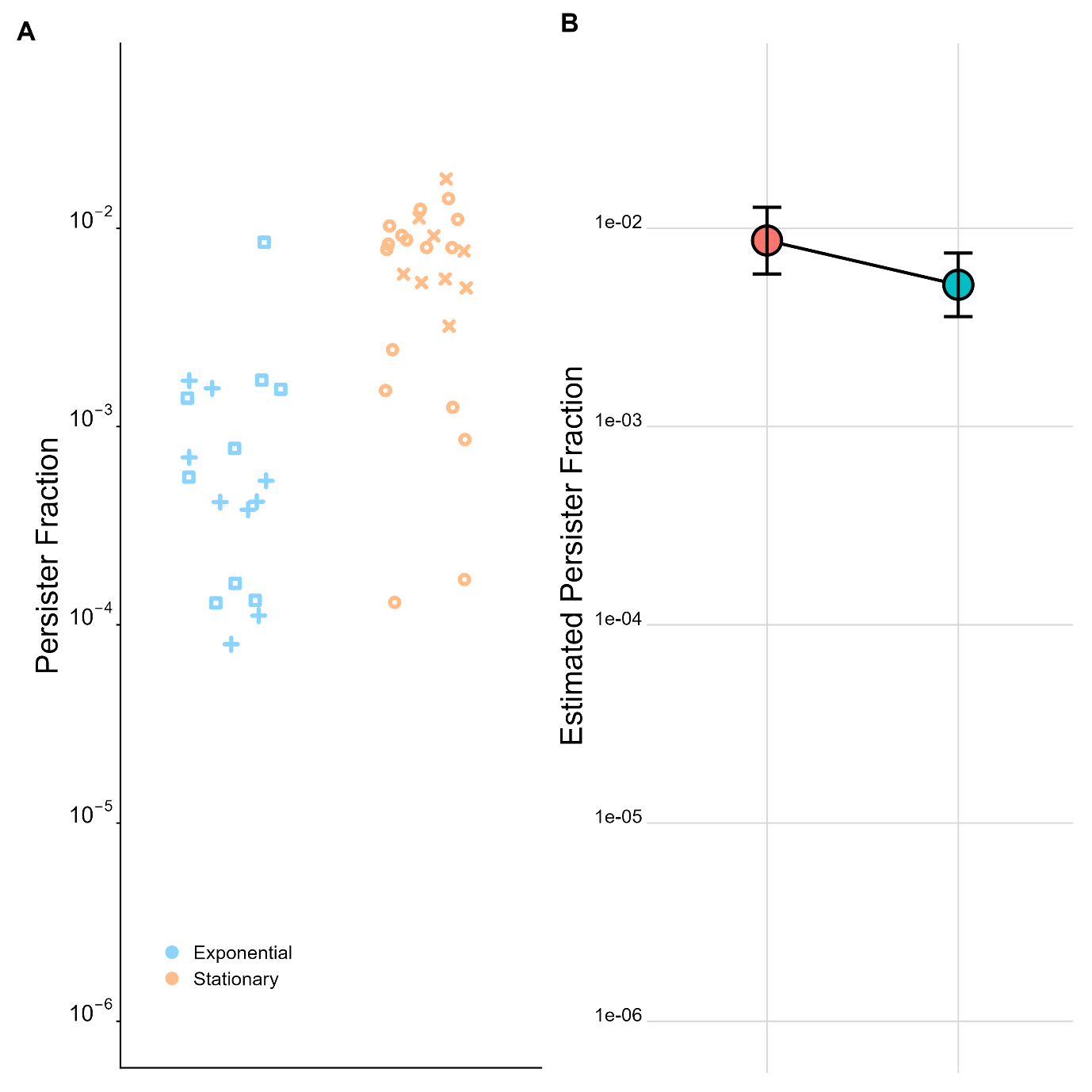

Figure S10. Parent persister fractions. **A**. Persister fractions of Exponential Parents at 3 hr (Boxes) and 6 hr (Crosses) and Stationary Parents at 18 hr (Circles) and 21 hr (Exes). **B**. Effect plot for intra-column time points (ns).

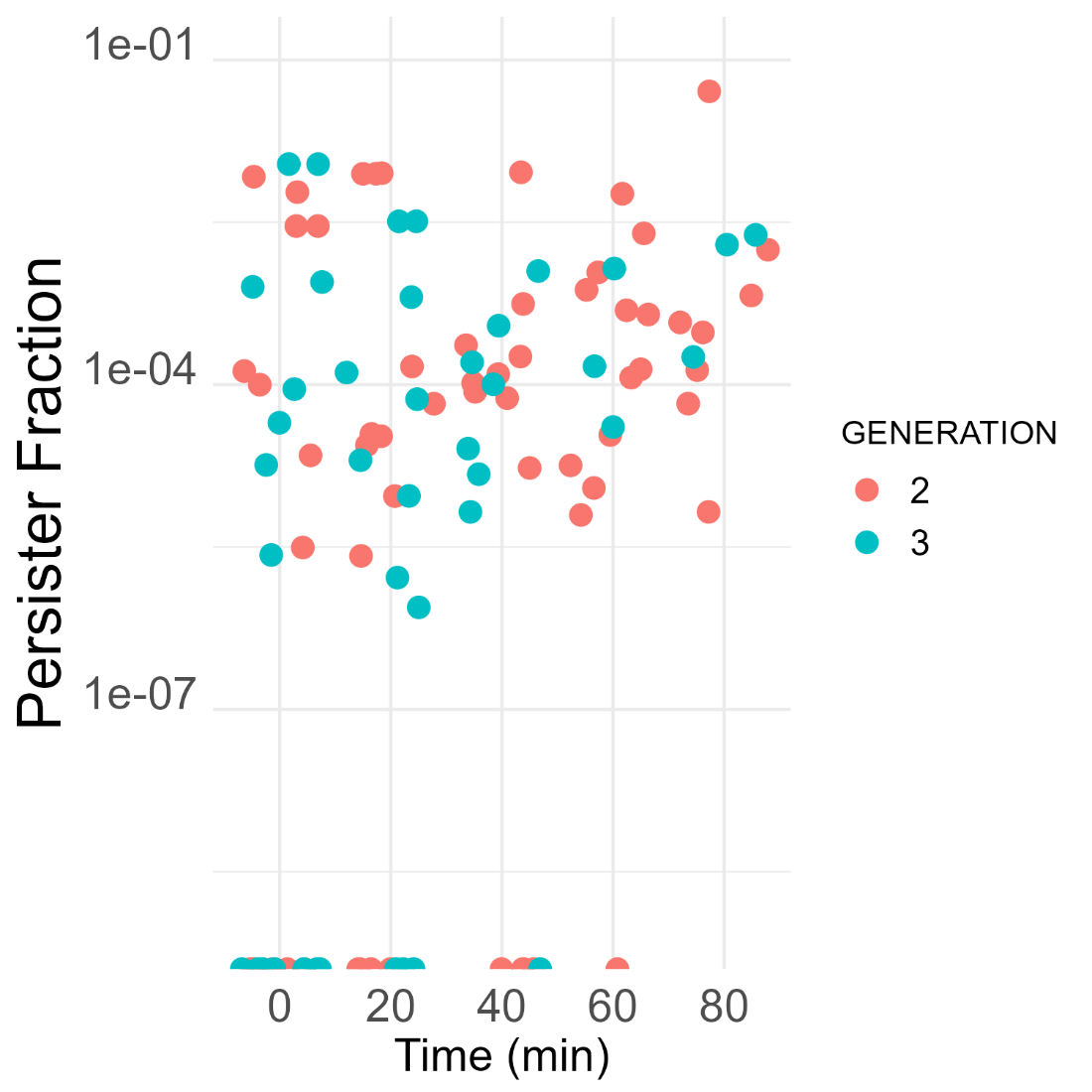

Figure S11. Persister fractions of daughter cells whether they were harvested at 84 min (Generation 2) or 126 min (Generation 3) from Baby Cell Column runs.

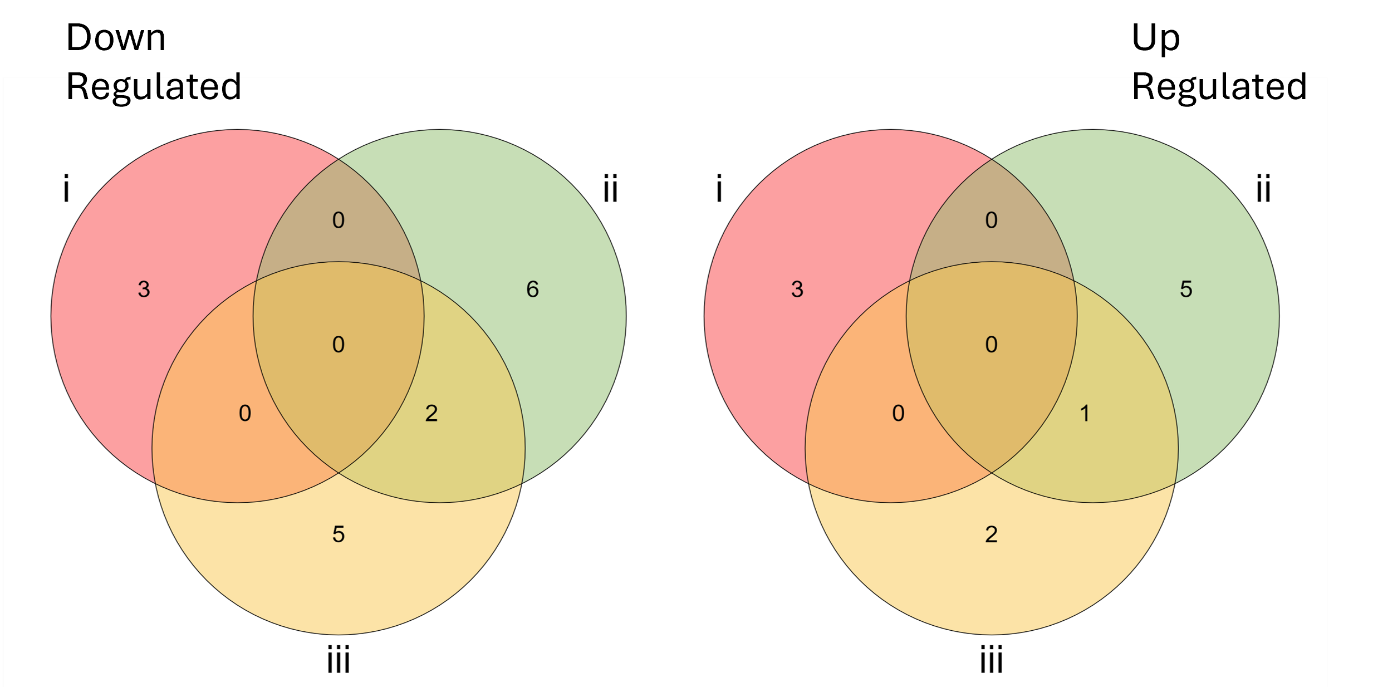

Figure S12. Venn Diagrams of significantly down- and up-regulated KEGG pathways in pairwise analyses of **i**. stationary daughters at 0 min vs at 60 min, **ii**. stationary daughters at 0 min vs their parents and **iii**. stationary daughters at 60 min vs their parents.

**Supplementary Tables**

Table S1. Model estimates for analysis of Parent cultures for the significant effect of growth phase on persister fraction (χ^2^_5_ = 18.19, p = 1.99e^-5^, n = 43) from Figure 1B and S1.

|  | **Estimate** | **lower 95%CI** | **upper 95%CI** |
| --- | --- | --- | --- |
| **Exponential** | 2.091e^-3^ | 1.268e^-3^ | 3.447e^-3^ |
| **Stationary** | 6.384e^-3^ | 4.751e^-3^ | 8.574e^-3^ |

Table S2. Model estimates for analysis of Daughter cultures only for the significant interaction between phase and time (χ^2^_14_ = 22.91, p = 1.32e^-4^, n = 104) from Figure 1DE and S2.

|  |  | **Estimate** | **lower 95%CI** | **upper 95%CI** |
| --- | --- | --- | --- | --- |
| **Exponential** | **0** | 2.174e^-5^ | 4.738e^-6^ | 9.976e^-5^ |
|  | **20** | 1.251e^-4^ | 4.180e^-5^ | 3.745e^-4^ |
|  | **40** | 3.158e^-4^ | 1.164e^-4^ | 8.563e^-4^ |
|  | **60** | 7.379e^-4^ | 2.582e^-4^ | 2.107e^-3^ |
|  | **80** | 1.039e^-3^ | 3.773e^-4^ | 2.857e^-3^ |
| **Stationary** | **0** | 1.310e^-3^ | 6.519e^-4^ | 2.630e^-3^ |
|  | **20** | 1.307e^-3^ | 6.558e^-4^ | 2.603e^-3^ |
|  | **40** | 9.834e^-4^ | 4.594e^-4^ | 2.104e^-3^ |
|  | **60** | 8.888e^-4^ | 4.182e^-4^ | 1.888e^-3^ |
|  | **80** | 3.683e^-3^ | 1.932e^-3^ | 7.009e^-3^ |

Table S3. Model estimates for analysis of Daughter cultures with their Parents of Exponential phase where there was a significant effect of time (χ^2^_10_ = 53.36, p < 0.001, n = 70) on the persister fraction and Stationary phase where there also was a significant effect of time time (χ^2^_10_ = 22.29, p < 0.001, n = 77 ) on the persister fraction from Figure 1DE and S3.

|  |  | **Estimate** | **lower 95%CI** | **upper 95%CI** |
| --- | --- | --- | --- | --- |
| **Exponential** | **Parent** | 1.697e^-4^ | 9.704e^-5^ | 2.969e^-4^ |
|  | **0** | 7.237e^-7^ | 1.248e^-7^ | 4.195e^-6^ |
|  | **20** | 2.634e^-6^ | 6.654e^-7^ | 1.043e^-5^ |
|  | **40** | 1.830e^-5^ | 7.579e^-6^ | 4.420e^-5^ |
|  | **60** | 8.891e^-5^ | 4.038e^-5^ | 1.958e^-4^ |
|  | **80** | 7.113e^-5^ | 3.077e^-5^ | 1.644e^-4^ |
| **Stationary** | **Parent** | 5.908e-3 | 4.049e-3 | 8.613e-3 |
|  | **0** | 1.804e-3 | 9.022e-4 | 3.603e-3 |
|  | **20** | 1.748e-3 | 8.932e-4 | 3.419e-3 |
|  | **40** | 1.302e-3 | 6.019e-4 | 2.816e-3 |
|  | **60** | 1.193e-3 | 5.552e-4 | 2.560e-3 |
|  | **80** | 3.839e-3 | 1.967e-3 | 7.479e-3 |

Table S4. Model estimates for analysis of Parents with and without 40 mM MOPS for the significant effect of growth phase (χ^2^_7_ = 32.09, p = 1.48e^-8^, n = 86) and the significant of MOPS on the persister fraction (χ^2^_7_ = 90.70, p < 2.2e^-16^, n = 86), from Figure 2A and S4.

|  | **Estimate** | **lower 95%CI** | **upper 95%CI** |
| --- | --- | --- | --- |
|  | 4.732e^-3^ | 3.237e^-3^ | 6.913e^-3^ |
| **40 mM MOPS** | 1.200e^-3^ | 7.426e^-4^ | 1.939e^-3^ |
| **Exponential** | 3.454e^-4^ | 2.083e^-4^ | 5.726e^-4^ |
| **Stationary** | 1.200e^-3^ | 7.426e^-4^ | 1.939e^-3^ |

Table S5. Model estimates for analysis of Daughters with and without 40 mM MOPS for the non-significant effect of MOPS, the significant effect of growth phase ( χ^2^_14_ = 33.84, p = 5.98e^-9^, n = 172) and the significant of time on the persister fraction (χ^2^_14_ = 33.14, p = 1.11e^-6^, n = 172), from Figure 2BC and S5.

|  |  | **Estimate** | **lower 95%CI** | **upper 95%CI** |
| --- | --- | --- | --- | --- |
|  |  | 6.162e-3 | 3.121e-3 | 1.186e-2 |
|  | **40 mM MOPS** | 5.997e-3 | 3.023e-3 | 1.213e-2 |
| **Exponential** | **0** | 1.620e-4 | 4.826e-5 | 5.434e-4 |
|  | **20** | 1.329e-3 | 5.424e-4 | 3.255e-3 |
|  | **40** | 2.637e-3 | 1.211e-3 | 5.730e-3 |
|  | **60** | 4.085e-3 | 1.679e-3 | 9.903e-3 |
|  | **80** | 4.679e-3 | 2.066e-3 | 1.056e-2 |
| **Stationary** | **0** | 6.141e-3 | 3.473e-3 | 1.084e-2 |
|  | **20** | 5.567e-3 | 3.080e-3 | 1.004e-2 |
|  | **40** | 4.907e-3 | 2.620e-3 | 9.169e-3 |
|  | **60** | 4.918e-3 | 2.607e-3 | 9.257e-3 |
|  | **80** | 7.258e-3 | 3.628e-3 | 1.447e-2 |

Table S6. Significantly enriched KEGGs from pairwise comparisons. *commonly enriched KEGGs in comparisons featuring non-persister forming transcriptomes.

| **Comparison** | **Persisters Fraction** | **Relative Regulation** | **KEGG** | **KEGG Name** | **padj** |
| --- | --- | --- | --- | --- | --- |
| **EXP 0 vs EXP 60** | ↑ | Down | eco00020* | TCA cycle | 0.00987 |
|  |  |  | eco00190* | Oxidative phosphorylation | 0.00149 |
|  |  |  | eco00240 | Pyrimidine metabolism | 0.03839 |
|  |  |  | eco00670 | One carbon pool by folate | 0.000849 |
|  |  |  | eco00730 | Thiamine metabolism | 0.00149 |
|  |  |  | eco00785 | Lipoic acid metabolism | 0.02862 |
|  |  |  | eco02040* | Flagellar assembly | 4.879e^-11^ |
|  |  | Up | — | — | — |
| **EXP 0 vs EXP Parent** | ↑ | Down | eco00020* | TCA cycle | 0.00274 |
|  |  |  | eco00190* | Oxidative phosphorylation | 0.00439 |
|  |  |  | eco00310 | Lysine degradation | 0.00391 |
|  |  |  | eco00410 | beta-Alanine metabolism | 0.00035 |
|  |  |  | eco00630 | Glyoxylate and dicarboxylate metabolism | 0.000712 |
|  |  |  | eco00920 | Sulfur metabolism | 9.37e^-06^ |
|  |  |  | eco01120 | Microbial metabolism in diverse environments | 4.635e^-08^ |
|  |  |  | eco02040* | Flagellar assembly | 2.852e^-07^ |
|  |  | Up | eco01232 | Nucleotide metabolism | 0.0448 |
|  |  |  | eco03010 | Ribosome | 2.441e^-31^ |
|  |  |  | eco03060 | Protein export | 0.002357 |
|  |  | Down | eco00250 | Alanine, aspartate and glutamate metabolism | 0.0188 |
| **EXP 60 vs EXP Parent** | ↔ |  | eco00310 | Lysine degradation | 0.000982 |
|  |  |  | eco00410 | beta-Alanine metabolism | 0.000935 |
|  |  |  | eco00630 | Glyoxylate and dicarboxylate metabolism | 0.03847 |
|  |  |  | eco01120 | Microbial metabolism in diverse environments | 0.000935 |
|  |  |  | eco02010 | ABC transporters | 0.00088 |
|  |  |  | eco02024 | Quorum sensing | 0.000982 |
|  |  | Up | eco00780 | Biotin metabolism | 0.00574 |
|  |  |  | eco03010 | Ribosome | 2.053e^-38^ |
|  |  |  | eco03060 | Protein export | 0.0307 |
| **STAT 0 vs STAT 60** | ↔ | Down | eco00730 | Thiamine metabolism | 0.0000319 |
|  |  |  | eco01240 | Biosynthesis of cofactors | 0.036 |
|  |  |  | eco02040 | Flagellar assembly | 5.0908e^-26^ |
|  |  | Up | eco00910 | Nitrogen metabolism | 0.0005458 |
|  |  |  | eco01310 | Nitrogen cycle | 0.0005458 |
|  |  |  | eco02020 | Two-component system | 1.3118e^-08^ |
| **STAT 0 vs STAT Parent** | ↑ | Down | eco00360 | Phenylalanine metabolism | 5.481e^-08^ |
|  |  |  | eco00650 | Butanoate metabolism | 0.04059 |
|  |  |  | eco00660 | C5-Branched dibasic acid metabolism | 0.03739 |
|  |  |  | eco00920 | Sulfur metabolism | 3.1636e^-09^ |
|  |  |  | eco01120 | Microbial metabolism in diverse environments | 0.000191 |
|  |  |  | eco01220 | Degradation of aromatic compounds | 0.000579 |
|  |  |  | eco02024 | Quorum sensing | 0.007401 |
|  |  |  | eco02030 | Bacterial chemotaxis | 0.0005799 |
|  |  | Up | eco00190 | Oxidative phosphorylation | 2.8109e^-10^ |
|  |  |  | eco00521 | Streptomycin biosynthesis | 0.04168 |
|  |  |  | eco01250 | Biosynthesis of nucleotide sugars | 0.00352 |
|  |  |  | eco01501 | beta-Lactam resistance | 0.000305 |
|  |  |  | eco03010 | Ribosome | 4.609e^-12^ |
|  |  |  | eco03440 | Homologous recombination | 0.002288 |
| **STAT 60 vs STAT Parent** | ↑ | Down | eco00250 | Alanine, aspartate and glutamate metabolism | 0.0188 |
|  |  |  | eco00310 | Lysine degradation | 0.00098 |
|  |  |  | eco00410 | beta-Alanine metabolism | 0.000935 |
|  |  |  | eco00630 | Glyoxylate and dicarboxylate metabolism | 0.03847 |
|  |  |  | eco01120 | Microbial metabolism in diverse environments | 0.000935 |
|  |  |  | eco02010 | ABC transporters | 0.000886 |
|  |  |  | eco02024 | Quorum sensing | 0.0009827 |
|  |  | Up | eco00780 | Biotin metabolism | 0.0057 |
|  |  |  | eco03010 | Ribosome | 2.0531e^-38^ |
|  |  |  | eco03060 | Protein export | 0.0307 |

Table S7. Differentially expressed genes of the eco00190 KEGG in pairwise comparisons. *uniquely down-regulated genes in non-persister forming transcriptomes.

| **Gene** | **EXP 0 vs EXP 60** | **EXP 0 vs EXP Parent** | **EXP 60 vs EXP Parent** | **STAT 0 vs STAT 60** | **STAT 0 vs STAT Parent** | **STAT 60 vs STAT Parent** |
| --- | --- | --- | --- | --- | --- | --- |
| *cyoE* | -1.513 |  |  | -2.576 | 1.036 | 3.651 |
| *cyoD* |  |  | 1.538 | -1.873 | 1.268 | 3.170 |
| *cyoC* |  |  |  | -1.447 | 1.923 | 3.401 |
| *cyoB* |  | 1.659 | 1.582 |  | 2.043 | 2.993 |
| *cyoA* |  | 2.152 | 1.808 |  | 2.301 | 2.801 |
| *sdhC* |  |  |  |  |  |  |
| *sdhD* |  |  |  |  |  |  |
| *sdhA* |  |  |  |  |  | 1.650 |
| *sdhB* |  | -1.340 |  |  | 1.313 | 2.015 |
| *cydA* |  | -1.662 | -1.752 |  |  |  |
| *cydB* |  | -1.746 | -1.753 |  |  |  |
| *appC* |  | -2.264 | -3.731 | 2.096 | 1.966 |  |
| *appB* | 1.738 | -2.411 | -4.138 | 2.249 | 2.009 |  |
| *ndh* | 2.126 | 3.298 |  | 1.771 | 3.912 | 2.162 |
| *nuoN* | -1.126 | -1.683 |  | -1.273 | 1.168 | 2.476 |
| *nuoM* | -1.153 | -1.781 |  | -1.120 | 1.544 | 2.699 |
| *nuoL* | -1.278 | -1.815 |  | -1.115 | 1.375 | 2.534 |
| *nuoK** | -1.254 | -1.227 |  |  | 1.623 | 2.678 |
| *nuoJ** | -1.281 | -1.378 |  |  | 1.854 | 2.692 |
| *nuoI** | -1.386 | -1.869 |  |  | 1.933 | 2.878 |
| *nuoH** | -1.268 | -1.652 |  |  | 2.060 | 2.893 |
| *nuoG** | -1.092 | -1.408 |  |  | 2.180 | 2.675 |
| *nuoF** | -1.306 | -1.404 |  |  | 2.068 | 2.611 |
| *nuoE* | -0.983 |  |  |  | 2.045 | 2.330 |
| *nuoC** | -0.901 | -0.911 |  |  | 1.822 | 1.833 |
| *nuoB* |  | -0.895 |  |  | 1.159 | 1.341 |
| *nuoA** | -0.756 | -0.799 |  |  | 0.933 | 1.337 |
| *ppk* |  |  |  |  |  |  |
| *atpC* |  | 1.038 | 1.137 |  | 2.142 | 2.675 |
| *atpD* |  | 0.973 | 1.093 |  | 2.584 | 2.937 |
| *atpG* |  | 1.008 | 1.205 |  | 2.689 | 3.029 |
| *atpA* |  | 1.220 | 1.353 |  | 2.813 | 3.174 |
| *atpH* |  | 1.097 | 1.243 |  | 2.617 | 2.888 |
| *atpF* |  | 1.102 | 1.380 |  | 2.551 | 2.950 |
| *atpE* |  | 1.051 | 1.148 |  | 2.369 | 2.752 |
| *atpB* |  |  | 0.863 |  | 1.698 | 2.071 |
| *frdD* |  | -1.598 |  |  | 1.412 | 1.097 |
| *frdC* |  | -1.709 |  |  | 1.600 | 1.442 |
| *frdB** | -1.957 | -2.005 |  |  | 1.264 | 1.441 |
| *frdA** | -2.130 | -1.976 |  |  | 0.733 | 1.621 |
| *ppa* |  | 1.731 | 1.844 |  | 2.380 | 2.765 |
| *cydX* |  | -1.462 | -1.433 |  |  |  |
| *appX* |  | -2.415 | -3.358 |  | 1.499 |  |

Table S8. Model estimates for analysis of Parents with and without 100 µM ZnCl2 for the significant effect of ZnCl_2_ (χ^2^_8_ = 10.23, p = 0.0013, n = 68), from Figure 4 and S7.

|  | **Estimate** | **lower 95%CI** | **upper 95%CI** |
| --- | --- | --- | --- |
|  | 1.099e^-3^ | 6.821e^-4^ | 1.771e^-3^ |
| **100 µM ZnCl_2_** | 4.636e^-4^ | 2.619e^-4^ | 8.205e^-4^ |

Table S9. Significantly differentially expressed genes from known persistence-related gene in E. coli from pairwise comparisons. *genes with higher expression in conditions where persister fractions were always present but higher in the pairwise comparison.

| **Gene** | **Comparison** | **Persister Fraction** | **log2FoldChange** | **padj** |
| --- | --- | --- | --- | --- |
| clpA | **EXP 0 vs EXP 60** | ↑ | — | ns |
|  | **EXP 0 vs EXP Parent** | ↑ | -0.770 | 0.048 |
|  | **EXP 60 vs EXP Parent** | ↔ | — | ns |
|  | **STAT 0 vs STAT 60** | ↔ | — | ns |
|  | **STAT 0 vs STAT Parent** | ↑ | — | ns |
|  | **STAT 60 vs STAT Parent** | ↑ | -1.209 | 0.011 |
|  | **EXP Parent vs STAT Parent** | ↑ | — | ns |
| clpB | **EXP 0 vs EXP 60** | ↑ | — | ns |
|  | **EXP 0 vs EXP Parent** | ↑ | -1.490 | 0.010 |
|  | **EXP 60 vs EXP Parent** | ↔ | -1.497 | 0.024 |
|  | **STAT 0 vs STAT 60** | ↔ | — | ns |
|  | **STAT 0 vs STAT Parent** | ↑ | -2.039 | 3.99e^-5^ |
|  | **STAT 60 vs STAT Parent** P | ↑ | -2.606 | 0.001 |
|  | **EXP Parent** **vs STAT Parent** | ↑ | -1.780 | 0.014 |
| clpX | **EXP 0 vs EXP 60** | ↑ | — | ns |
|  | **EXP 0 vs EXP Parent** | ↑ | — | ns |
|  | **EXP 60 vs EXP Parent** | ↔ | — | ns |
|  | **STAT 0 vs STAT 60** | ↔ | — | ns |
|  | **STAT 0 vs STAT Parent** | ↑ | -0.870 | 0.043 |
|  | **STAT 60 vs STAT Parent** | ↑ | -1.104 | 0.014 |
|  | **EXP Parent** **vs STAT Parent** | ↑ | — | ns |
| dnaJ* | **EXP 0 vs EXP 60** | ↑ | — | ns |
|  | **EXP 0 vs EXP Parent** | ↑ | — | ns |
|  | **EXP 60 vs EXP Parent** | ↔ | — | ns |
|  | **STAT 0 vs STAT 60** | ↔ | — | ns |
|  | **STAT 0 vs STAT Parent** | ↑ | -0.958 | 0.015 |
|  | **STAT 60 vs STAT Parent** | ↑ | -1.906 | 0.001 |
|  | **EXP Parent** **vs STAT Parent** | ↑ | -1.565 | 0.006 |
| dnaK | **EXP 0 vs EXP 60** | ↑ | — | ns |
|  | **EXP 0 vs EXP Parent** | ↑ | — | ns |
|  | **EXP 60 vs EXP Parent** | ↔ | — | ns |
|  | **STAT 0 vs STAT 60** | ↔ | — | ns |
|  | **STAT 0 vs STAT Parent** | ↑ | -0.902 | 0.015 |
|  | **STAT 60 vs STAT Parent** | ↑ | — | ns |
|  | **EXP Parent** **vs STAT Parent** | ↑ | -1.617 | 0.025 |
| ibpA | **EXP 0 vs EXP 60** | ↑ | — | ns |
|  | **EXP 0 vs EXP Parent** | ↑ | — | ns |
|  | **EXP 60 vs EXP Parent** | ↔ | — | ns |
|  | **STAT 0 vs STAT 60** | ↔ | — | ns |
|  | **STAT 0 vs STAT Parent** | ↑ | — | ns |
|  | **STAT 60 vs STAT Parent** | ↑ | -2.001 | 0.030 |
|  | **EXP Parent** **vs STAT Parent** | ↑ | -3.551 | 0.000 |
| mqsA* | **EXP 0 vs EXP 60** | ↑ | — | ns |
|  | **EXP 0 vs EXP Parent** | ↑ | — | ns |
|  | **EXP 60 vs EXP Parent** | ↔ | — | ns |
|  | **STAT 0 vs STAT 60** | ↔ | — | ns |
|  | **STAT 0 vs STAT Parent** | ↑ | -2.955 | 1.88e^-11^ |
|  | **STAT 60 vs STAT Parent** | ↑ | -2.314 | 3.32e^-07^ |
|  | **EXP Parent** **vs STAT Parent** | ↑ | -1.896 | 1.70e^-04^ |
| mqsR | **EXP 0 vs EXP 60** | ↑ | — | ns |
|  | **EXP 0 vs EXP Parent** | ↑ | — | ns |
|  | **EXP 60 vs EXP Parent** | ↔ | — | ns |
|  | **STAT 0 vs STAT 60** | ↔ | — | ns |
|  | **STAT 0 vs STAT Parent** | ↑ | — | ns |
|  | **STAT 60 vs STAT Parent** | ↑ | -2.561 | 4.91e^-10^ |
|  | **EXP Parent** **vs STAT Parent** | ↑ | -1.950 | 6.49e^-4^ |
| recA | **EXP 0 vs EXP 60** | ↑ | 1.211 | 6.03e^-6^ |
|  | **EXP 0 vs EXP Parent** | ↑ | 0.630 | 1.02e^-2^ |
|  | **EXP 60 vs EXP Parent** | ↔ | 0.585 | 4.52e^-2^ |
|  | **STAT 0 vs STAT 60** | ↔ | — | ns |
|  | **STAT 0 vs STAT Parent** | ↑ | 1.688 | 1.76e^-7^ |
|  | **STAT 60 vs STAT Parent** | ↑ | 1.596 | 5.31e^-7^ |
|  | **EXP Parent** **vs STAT Parent** | ↑ | 0.950 | 0.037 |
| relE* | **EXP 0 vs EXP 60** | ↑ | — | ns |
|  | **EXP 0 vs EXP Parent** | ↑ | — | ns |
|  | **EXP 60 vs EXP Parent** | ↔ | — | ns |
|  | **STAT 0 vs STAT 60** | ↔ | — | ns |
|  | **STAT 0 vs STAT Parent** | ↑ | -2.410 | 2.33e^-8^ |
|  | **STAT 60 vs STAT Parent** | ↑ | -2.232 | 1.05e^-6^ |
|  | **EXP Parent** **vs STAT Parent** | ↑ | -1.509 | 0.004 |
| rpoS | **EXP 0 vs EXP 60** | ↑ | -2.211 | 1.79e^-4^ |
|  | **EXP 0 vs EXP Parent** | ↑ | — | ns |
|  | **EXP 60 vs EXP Parent** | ↔ | -2.680 | 5.25e^-6^ |
|  | **STAT 0 vs STAT 60** | ↔ | — | ns |
|  | **STAT 0 vs STAT Parent** | ↑ | -1.996 | 3.80e^-5^ |
|  | **STAT 60 vs STAT Parent** | ↑ | -2.124 | 2.17e^-4^ |
|  | **EXP Parent vs STAT Parent** | ↑ | — | ns |
| dinI | **EXP 0 vs EXP 60** | ↑ | 0.755 | 0.047 |
|  | **EXP 0 vs EXP Parent** | ↑ | — | ns |
|  | **EXP 60 vs EXP Parent** | ↔ | — | ns |
|  | **STAT 0 vs STAT 60** | ↔ | — | ns |
|  | **STAT 0 vs STAT Parent** | ↑ | 1.312 | 0.013 |
|  | **STAT 60 vs STAT Parent** | ↑ | 1.745 | 2.33e^-4^ |
|  | **EXP Parent** **vs STAT Parent** | ↑ | 1.318 | 0.046 |
| dinJ | **EXP 0 vs EXP 60** | ↑ | -1.764 | 1.17e^-5^ |
|  | **EXP 0 vs EXP Parent** | ↑ | — | ns |
|  | **EXP 60 vs EXP Parent** | ↔ | -1.376 | 0.00089 |
|  | **STAT 0 vs STAT 60** | ↔ | — | ns |
|  | **STAT 0 vs STAT Parent** | ↑ | -3.469 | 3.136e^-14^ |
|  | **STAT 60 vs STAT Parent** | ↑ | -2.750 | 1.382e^-8^ |
|  | **EXP Parent vs STAT Parent** | ↑ | -1.569 | 0.0137 |
| hslU | **EXP 0 vs EXP 60** | ↑ | — | ns |
|  | **EXP 0 vs EXP Parent** | ↑ | — | ns |
|  | **EXP 60 vs EXP Parent** | ↔ | — | ns |
|  | **STAT 0 vs STAT 60** | ↔ | — | ns |
|  | **STAT 0 vs STAT Parent** | ↑ | — | ns |
|  | **STAT 60 vs STAT Parent** | ↑ | — | ns |
|  | **EXP Parent vs STAT Parent** | ↑ | -1.163 | 0.027 |
| tisB | **EXP 0 vs EXP 60** | ↑ | — | ns |
|  | **EXP 0 vs EXP Parent** | ↑ | — | ns |
|  | **EXP 60 vs EXP Parent** | ↔ | — | ns |
|  | **STAT 0 vs STAT 60** | ↔ | -0.753 | 0.037 |
|  | **STAT 0 vs STAT Parent** | ↑ | -0.900 | 0.004 |
|  | **STAT 60 vs STAT Parent** | ↑ | — | ns |
|  | **EXP Parent vs STAT Parent** | ↑ | — | ns |
